# The level of Wnt signalling modulates notochord cell fate decisions in mouse gastruloids: the Wnt Goldilocks effect on *Eomes* expression

**DOI:** 10.64898/2026.12.10.772796

**Authors:** Soyeon Park, Gabriel Torregrosa-Cortés, Alfonso Martinez Arias

## Abstract

The notochord, a transient cellular midline structure, emerging from the axial mesoderm in the anterior primitive streak, provides signalling cues to the surrounding tissues and structural support to the developing embryo. While several genes important for notochord formation have been identified, the underlying mechanisms for notochord cell fate specification remain elusive. In this context, we explore and establish the conditions for notochord formation from the perspective of Wnt and Nodal interaction. Gastruloids, three-dimensional *in vitro* embryonic stem cell models, induced with a Wnt agonist Chiron, have been shown to recapitulate mainly the posterior region of the gastrulating embryo but lack the notochord. We show that decreasing Wnt activation by altering the dose of Chiron treatment increases notochord cell fate specification in gastruloids. Similar to the embryo, we observe that gastruloids sequentially upregulate genes involved in gastrulation, primitive streak, and notochord. We also demonstrate that the level of Wnt signalling modulates the anterior mesoderm transcription factor *Eomes* and notochord-related gene expression, including the notochord-specific transcription factor *Noto*. In particular, we discern a positive correlation between the gene expression of *Eomes* and *Noto* in gastruloids. We observe *Eomes* expression at 72 hours exhibits a biphasic response to the level of Wnt activation and identify a potential *Eomes*-inhibitory threshold range of the level of Wnt signalling. The optimal conditions for *Eomes* gene expression fall within a specific, moderate range of Wnt signalling, hence the Wnt Goldilocks effect on *Eomes* expression. As *Eomes* and notochord formation are downstream of Nodal signalling, this suggests crosstalk between Wnt and Nodal signalling. Our study illustrates the potential of gastruloids as powerful models to study the formation of the notochord, to understand the role of signalling pathways on gene expression, and to probe into intricate interactions between signalling pathways.

## Introduction

Gastrulation is an early embryonic developmental process during which cell proliferation, migration and specification occur (Arnold & Robertson, 2009; P. P. Tam & Behringer, 1997). The onset of gastrulation is controlled by several signalling pathways, including Nodal and Wnt (Conlon et al., 1994; Dunn et al., 2004; Liu et al., 1999). While both pathways co-regulate mesoderm formation (Estarás et al., 2017; Reid et al., 2012), high-to-moderate levels of Nodal signalling are required for the formation of anterior structures, such as the endoderm, prechordal plate and notochord (Arnold & Robertson, 2009; Dunn et al., 2004; Lu & Robertson, 2004; Norris et al., 2002; Thisse et al., 2000; Vincent et al., 2003). By contrast, high levels of Wnt signalling govern posterior structure and tail bud development in the embryo (Takada et al., 1994; Ukita et al., 2009).

The initiation of gastrulation is marked by the formation of the primitive streak, which is a linear band of thickened epiblast at the posterior end of the embryo (Arendt & Nübler-Jung, 1999; Arnold & Robertson, 2009; Downs & Davies, 1993). The primitive streak expresses several genes, including the Nodal target gene *Eomes* and Wnt target gene *Bra* (Arnold et al., 2000; Arnold & Robertson, 2009; Brennan et al., 2001; Liu et al., 1999; Nowotschin et al., 2013; Simon et al., 2017). As gastrulation progresses, the primitive streak elongates and by the late-streak stage, the anterior primitive streak reaches the distal end of the embryo and is marked by *FoxA2* and *Bra* expression (Downs & Davies, 1993; Herrmann, 1991; Kinder et al., 2001). While *FoxA2* is found specifically at the anterior primitive streak, *Bra* is found throughout the primitive streak (Herrmann, 1991; Kinder et al., 2001). The cells at the anterior primitive streak condense to form the node and give rise to the endoderm, prechordal plate and notochord (Bardot & Hadjantonakis, 2020; R. S. P. Beddington, 1994; R. S. Beddington & Robertson, 1999; K. A. Lawson et al., 1991; Sulik et al., 1994; P. P. L. Tam & Beddington, 1987). The node and nascent notochord are positive for *Noto*, a notochord-specific transcription factor (Ben Abdelkhalek et al., 2004; Plouhinec et al., 2004; Yamanaka et al., 2007).

The notochord is a rod-like, midline structure, which provides structural support to the developing embryo and signalling cues to the surrounding tissues, such as the neural tube, paraxial mesoderm and endoderm (Balmer et al., 2016; Cleaver et al., 2000; Corallo et al., 2015; L. Lawson & Harfe, 2015; Litingtung & Chiang, 2000; Stemple, 2005). In mouse embryos, notochord cell fate specification has been difficult to study due to its transient nature, paucity of notochord cells and lack of notochord-specific transcription factors. To better understand mammalian notochord development, several protocols have been developed for *in vitro* notochord models with pluripotent stem cells (Colombier et al., 2020; Diaz-Hernandez et al., 2020; Rito et al., 2024; Robles-Garcia et al., 2023; Schifferl et al., 2023; Sheyn et al., 2019; Tang et al., 2018; Warin et al., 2024; Winzi et al., 2011; Zhang et al., 2020). The overarching theme is to use pluripotent stem cells, induce differentiation into anterior primitive streak-like cells, positive for *FoxA2* and *Bra*, and then promote the differentiation of these cells into notochord-like cells. However, there is a lack of standardized protocol and studies use different combinations and lengths of treatment. Some protocols require forced expression of transcription factors important for notochord, namely *Bra*, *FoxA2*, and *Noto*, to increase the efficiency of notochord differentiation. To date, there are few protocols for mouse notochord models, suggesting a gap in our understanding of mouse notochord formation.

Gastruloids are 3-dimensional *in vitro* embryonic stem cell (ESC) models, which are known to recapitulate the posterior region of the gastrulating embryo (Turner, Girgin, et al., 2017; Van Den Brink et al., 2014). In the conventional protocol, gastruloids are treated with 3.0 μM Chiron to activate Wnt signalling between 48 to 72 hours post-aggregation (hpa) (Anlas et al., 2021; Turner, Girgin, et al., 2017; Van Den Brink et al., 2014). These gastruloids lack the brain, extraembryonic tissues, and the notochord (Beccari et al., 2018; Suppinger et al., 2023; Turner, Girgin, et al., 2017; Van Den Brink et al., 2014). While it has been suggested that the lack of anterior structures is due to high Wnt activation, the reason for the lack of notochord has been unclear. Since high Wnt signalling leads to anterior truncation and posterior marker expansion in the embryo (Ishikawa et al., 2003; Mukhopadhyay et al., 2001) and the notochord develops from the anterior primitive streak (R. S. P. Beddington, 1994; Kinder et al., 2001; Sulik et al., 1994), we investigated whether decreasing the level of Wnt signalling activation in gastruloids altered notochord cell fate decisions. We find that the level of Wnt signalling at the early stages of gastruloid formation modulates *Eomes* and notochord-related gene expression, which are downstream of Nodal signalling (Brennan et al., 2001; Conlon et al., 1994; Dunn et al., 2004; Nowotschin et al., 2013; Simon et al., 2017; Thisse et al., 2000; Vincent et al., 2003). Using gastruloids, we explored the relationship between Wnt and Nodal signalling pathways. We demonstrate that Wnt and Nodal signalling co-regulate genes involved in gastrulation and primitive streak. We also identify an *Eomes*-inhibitory *Bra* threshold range, suggesting that the level of Wnt signalling determines the type of interaction it has with Nodal signalling.

## Results

### Level of Wnt signalling alters notochord cell fate decisions in gastruloids

*Bra* is a well-known target gene of the canonical Wnt signalling pathway (Liu et al., 1999; Yamaguchi et al., 1999), containing two functional TCF/LEF binding sites within its promoter (Arnold et al., 2000). We first investigated the effect of altering the dose of Chiron treatment (DMSO, 0.5, 1.0, or 3.0 μM) between 48 to 72 hpa on the level of Wnt signalling in gastruloids by examining *Bra* gene expression immediately post-treatment (Fig.1A). *Bra* mRNA levels increased in a Chiron dose-dependent manner at 72 hpa, suggesting that higher doses of Chiron induced higher levels of Wnt signalling in gastruloids (Fig.1B,C).

**Figure 1.**
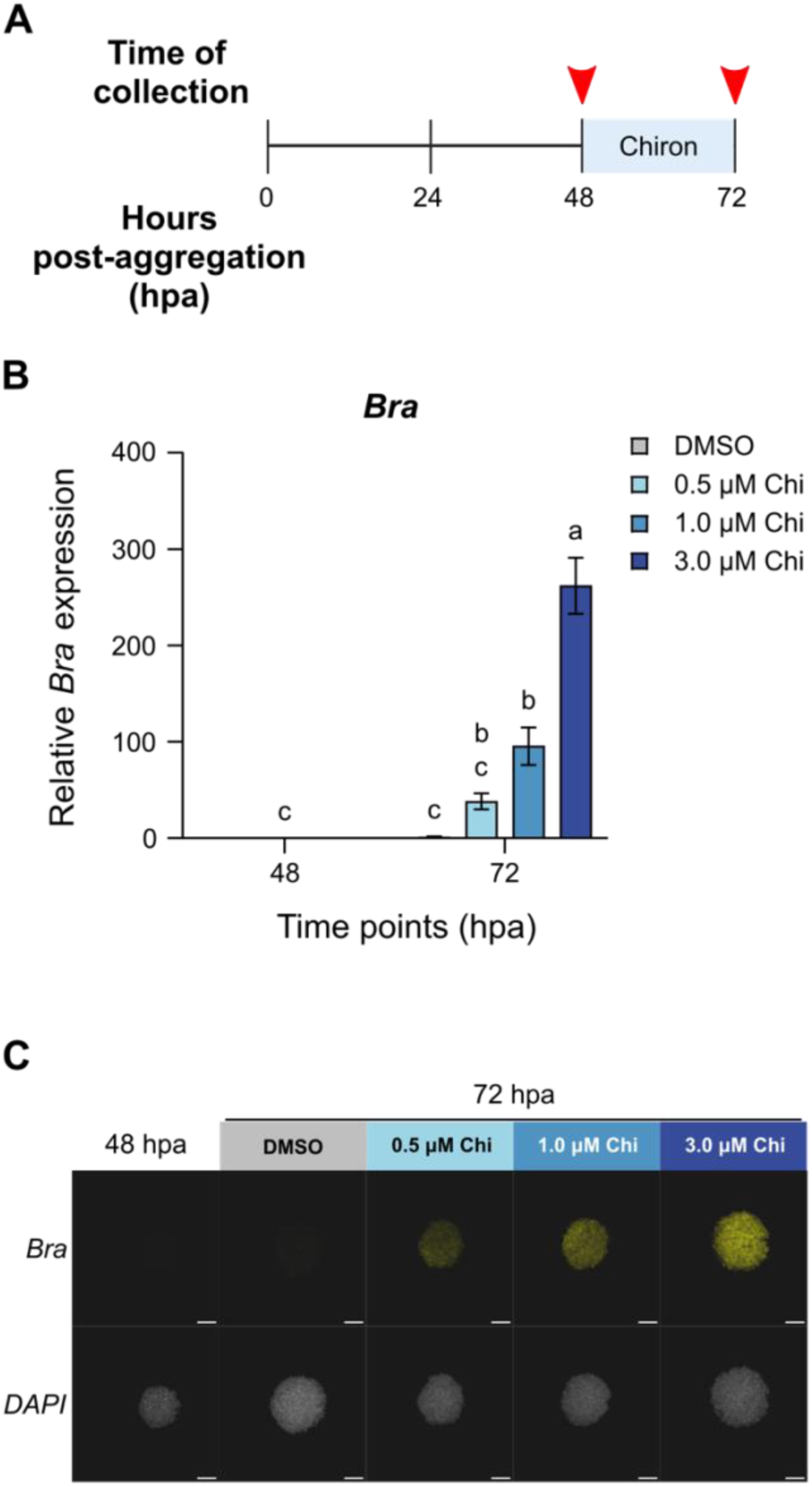
*Bra* gene expression at 72 hpa positively correlates with the dose of Chiron treatment between 48 to 72 hpa in E14 mouse gastruloids. (A) Schematic diagram of the experimental timeline. Cells were seeded on U-bottom 96-well plates. After 48 hours, aggregates were treated for 24 hours with various doses of Chiron (0.5, 1.0, or 3.0 μM) or DMSO. Gastruloids were collected at 48 hpa (pre-treatment) and at 72 hpa (24 hours post-treatment). Gastruloids were collected for analysis at 48 and 72 hpa, as indicated by the red arrowheads. **(B)** RT-qPCR analysis of *Bra* expression, normalized to housekeeping genes *Atp5pb* and *Hmbs*. Bar graphs summarize the results of three independent experiments (mean ± SEM). Bars with different letters are statistically different from one another, as determined by two-way ANOVA followed by Tukey’s post-hoc test (p<0.05). The data is a subset of the RT-qPCR time course experiment (48-144 hpa); the full data can be found in Figure 5. **(C)** HCR staining of *Bra* mRNA (yellow) expression (n=1). DAPI was used to visualize chromatin (grey). Images are maximum intensity projections of confocal microscopy images of a representative gastruloid at 48 and 72 hpa. Scale bars = 100 μm.

We then performed RNA-sequencing to investigate the effect of modulating the level of Wnt signalling on gene expression in 120-hour gastruloids (Fig.2A), as most cells have committed to the three germ layers by this time point (Suppinger et al., 2023). The principal component analysis (PCA) plot revealed that the samples were organized in a concentration-dependent manner (Fig.2B). The 0.5 and 1.0 μM Chiron-treated samples clustered together, showing high transcriptomic similarity between the two groups. The 0.5 μM Chiron-treated samples were closer to the DMSO-treated samples, while the 1.0 μM Chiron-treated samples were closer to the 3.0 μM Chiron-treated samples, indicating a slightly higher similarity in the transcriptomic profiles between 0.5 μM Chiron- and DMSO-treated groups, and 1.0 and 3.0 μM Chiron-treated groups.

**Figure 2.**
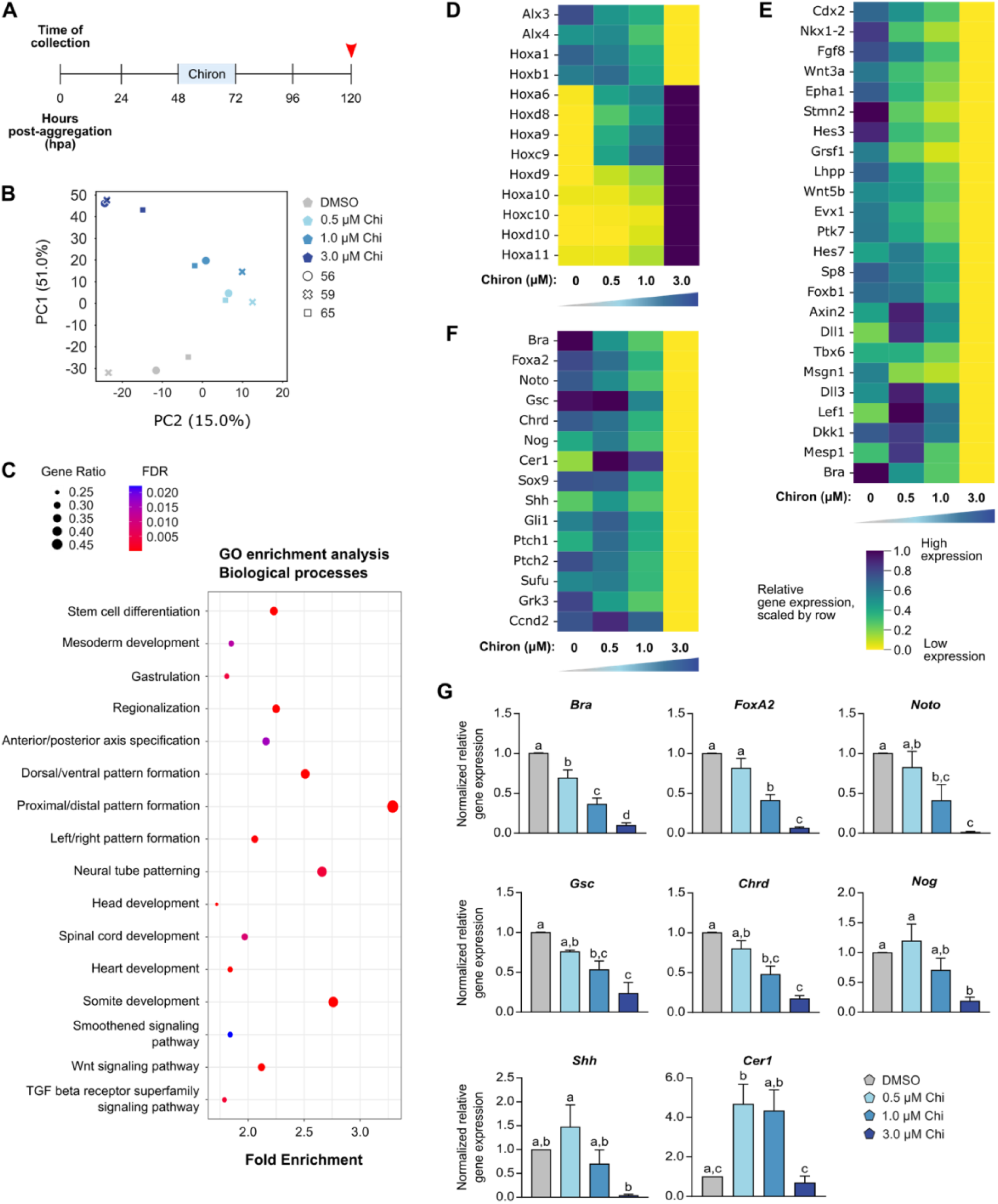
Dose of Chiron negatively correlates with notochord-related genes in 120-hour gastruloids. **(A)** Schematic diagram of the experimental timeline of the RNA-seq and RT-qPCR data. Aggregates were treated with various doses of Chiron between 48 to 72 hpa. RNA was extracted at 120 hpa, as indicated by the red arrowhead. **(B)** Batch-corrected PCA plot of 120-hour gastruloids treated with vehicle (DMSO), 0.5, 1.0, or 3.0 μM Chiron. Data points of different experiments (Experiments 56, 59 and 65) are identified by the different geometric shapes. **(C)** Gene Ontology (biological processes) analysis of differentially expressed genes in 120-hour gastruloids, treated with various concentrations of Chiron. FDR = false discovery rate. **(D-F)** Heatmap of normalized counts of differentially expressed markers for **(D)** anterior-posterior patterning, **(E)** caudal epiblast, neuromesodermal progenitors, mesoderm, and **(F)** notochord in 120-hour gastruloids, treated with varying concentrations of Chiron. The colour of the heatmap was scaled by row (gene), to help visualize the relative gene expression over different Chiron concentrations. **(G)** RT-qPCR analysis examining the mRNA levels of *Bra* (n=6), *FoxA2* (n=6), *Noto* (n=6), *Gsc* (n=3), *Chrd* (n=3), *Nog* (n=6), *Shh* (n=6) and *Cer1* (n=3) in 120-hour gastruloids. Gene expression was normalized to the housekeeping genes *Atp5pb* and *Hmbs*. Bar graphs summarize the results of three or six independent experiments (mean ± SEM). Bars with different letters are statistically different from one another as determined by one-way ANOVA followed by Tukey’s post-hoc test (p<0.05).

To identify the biological processes that were altered by Chiron concentration, GO enrichment analysis was performed. The dose of Chiron modulated genes involved in differentiation, embryo patterning, and notochord (Fig.2C). Enrichment of GO terms related to embryo patterning included regionalization, anterior-posterior axis specification, dorso-ventral pattern formation, and proximal-distal pattern formation. GO terms related to differentiation consisted of stem cell differentiation, mesoderm development, and gastrulation, while enriched notochord-related GO terms were left-right patterning, neural tube patterning, spinal cord development, and Shh/smoothened signalling pathway.

To better visualize the Chiron concentration-dependent effects on the genes involved in the enriched GO terms, the differentially expressed genes (DEGs) related to anterior-posterior patterning, mesodermal differentiation, and notochord were plotted onto a heatmap. Consistent with the role of Wnt as a posteriorizing agent in the embryo, lower Chiron doses led to higher expression of anterior patterning genes (Fig.2D). On the other hand, increasing Chiron concentrations induced higher expression of posterior *Hox* genes (Fig.2D). When we plotted the markers for caudal epiblast, neuromesodermal progenitors, and mesoderm, we found a negative correlation between the dose of Chiron treatment and the expression of these genes (Fig.2E). Genes involved in the notochord and sonic hedgehog signalling, an important pathway related to the notochord, also decreased with increasing doses of Chiron (Fig.2F). The negative correlation between the dose of Chiron and notochord-related genes was further validated with RT-qPCR analysis (Fig.2G).

To visualize the localization of notochord-like cells, we performed HCR on 120-hour gastruloids. Consistent with the gene expression analysis, gastruloids treated with DMSO, 0.5, or 1.0 μM Chiron expressed high mRNA levels of the notochord-related genes, *FoxA2* and *Bra* (Fig.3C). In DMSO controls, *Bra* expression was mainly observed at the periphery of the gastruloid and co-localized with *FoxA2* (Fig.3C). *FoxA2* localization was broader than that of *Bra* and was detected in *Bra*-negative regions (Fig.3C). In 0.5 or 1.0 μM Chiron-treated samples, *Bra* was primarily localized to the mid-posterior region, co-localizing with *FoxA2* (Fig.3C). However, *FoxA2* extended towards the anterior region, where *Bra* was absent (Fig.3C). One interesting observation was that broad expression of both *FoxA2* and *Bra* was observed in less elongated and oval gastruloids, while more confined or line-like co-localization of the two genes were found in more elongated gastruloids (Fig.3C). Relative to the other conditions, 3.0 μM Chiron-treated samples expressed low levels of *FoxA2* and *Bra*, with a small, *FoxA2*+/*Bra*+ area in the posterior region, consistent with previous reports that notochord-like cells are low in gastruloids of the conventional protocol (Fig.3C).

**Figure 3.**
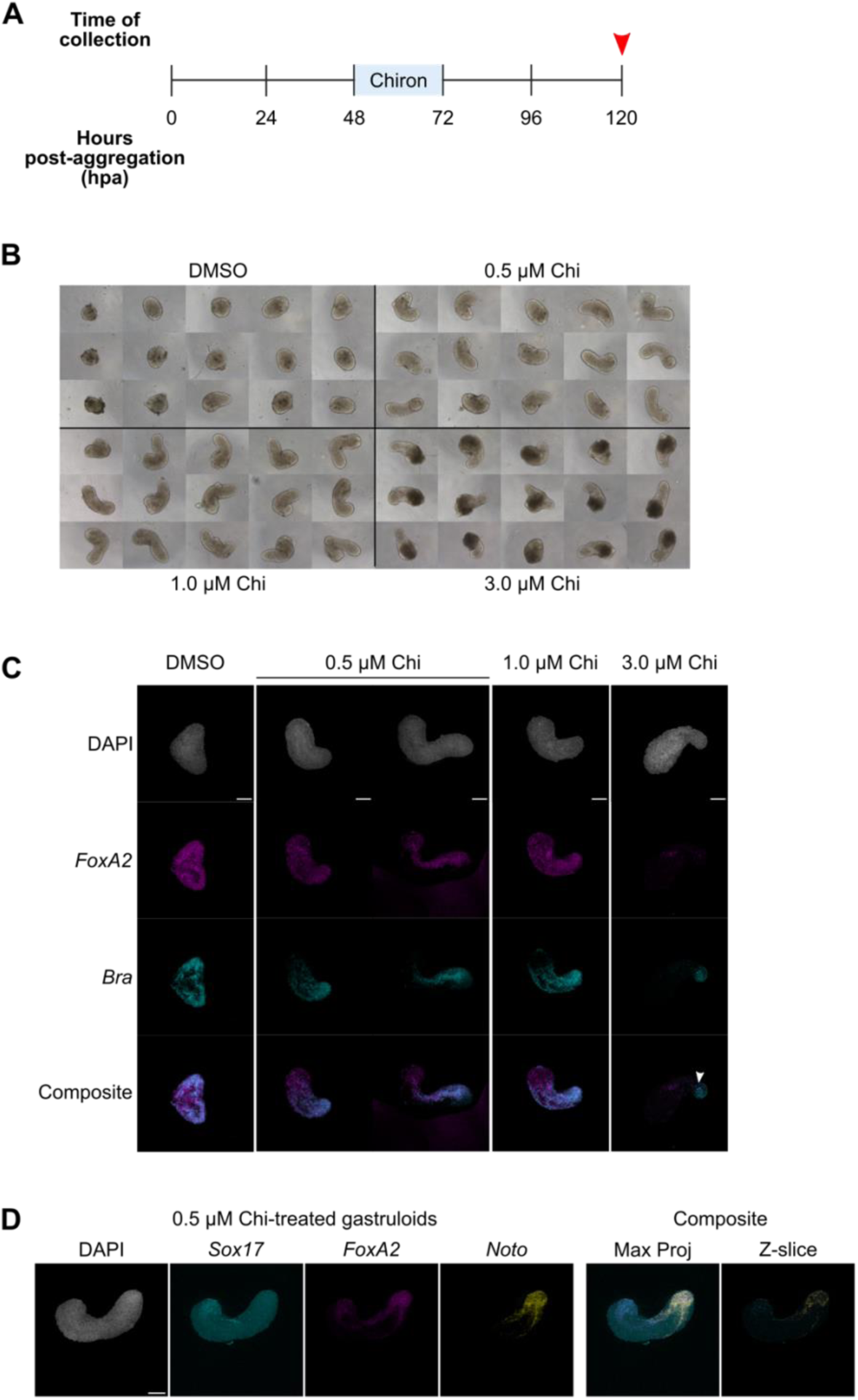
Notochord-like cells are present in 120-hour gastruloids treated with lower dose of Chiron between 48 to 72 hpa. **(A)** Schematic diagram of the experimental timeline. At 48 hpa, aggregates were treated with various doses of Chiron (0, 0.5, 1.0, or 3.0 μM) for 24 hours. Gastruloids were collected at 120 hpa (n=1). **(B)** Bright-field images of 120-hour gastruloids treated with varying concentrations of Chiron. **(C)** HCR staining of *FoxA2* (magenta) and *Bra* (cyan) mRNA expression. DAPI was used to visualize chromatin (grey). White arrowhead points to the FoxA2+/Bra+ double-positive region in the 3.0 μM-treated gastruloid. Images are maximum intensity projections of confocal microscopy images of a representative gastruloid. Scale bars = 200 μm. (**D**) HCR staining of *Sox17* (cyan), *FoxA2* (magenta) and *Noto* (yellow) mRNA expression. DAPI was used to visualize chromatin (grey). Images are maximum intensity projections of confocal microscopy images of a representative gastruloid, unless specified otherwise. Scale bars = 200 μm.

To further confirm that the *FoxA2*/*Bra* double-positive regions were indeed notochord, we examined the mRNA expression of a notochord-specific transcription factor *Noto* in 120-hour 0.5 μM Chiron-treated gastruloids (Fig.3D). Similar to *Bra*, *Noto* expression was observed in the mid-posterior region of the gastruloid and co-localized with *FoxA2* (Fig.3D). Of note, the anterior *FoxA2*+/*Noto*- region was positive for the endoderm marker *Sox17*, suggesting that the anterior *FoxA2*-expressing region in gastruloids may be endoderm (Fig.3D). Overall, these data show that substantial amounts of notochord-like cells are present in 120-hour gastruloids treated with DMSO, 0.5, and 1.0 μM Chiron, but not 3.0 μM Chiron.

As Chiron is a pharmacological Wnt agonist that may induce effects different from Wnt proteins, we also investigated the effect of treating gastruloids with various doses of Wnt3a (BSA, 50, 100, or 200 ng/mL) on notochord-related gene expression (Fig.4A). The PCA plot of the RNA-seq data showed that the BSA and DMSO samples clustered together (Fig.4C, blue circle). Pairwise DEG analysis identified no significant DEGs between BSA versus DMSO. These data demonstrated that the controls exhibited highly similar transcriptomic profiles.

**Figure 4.**
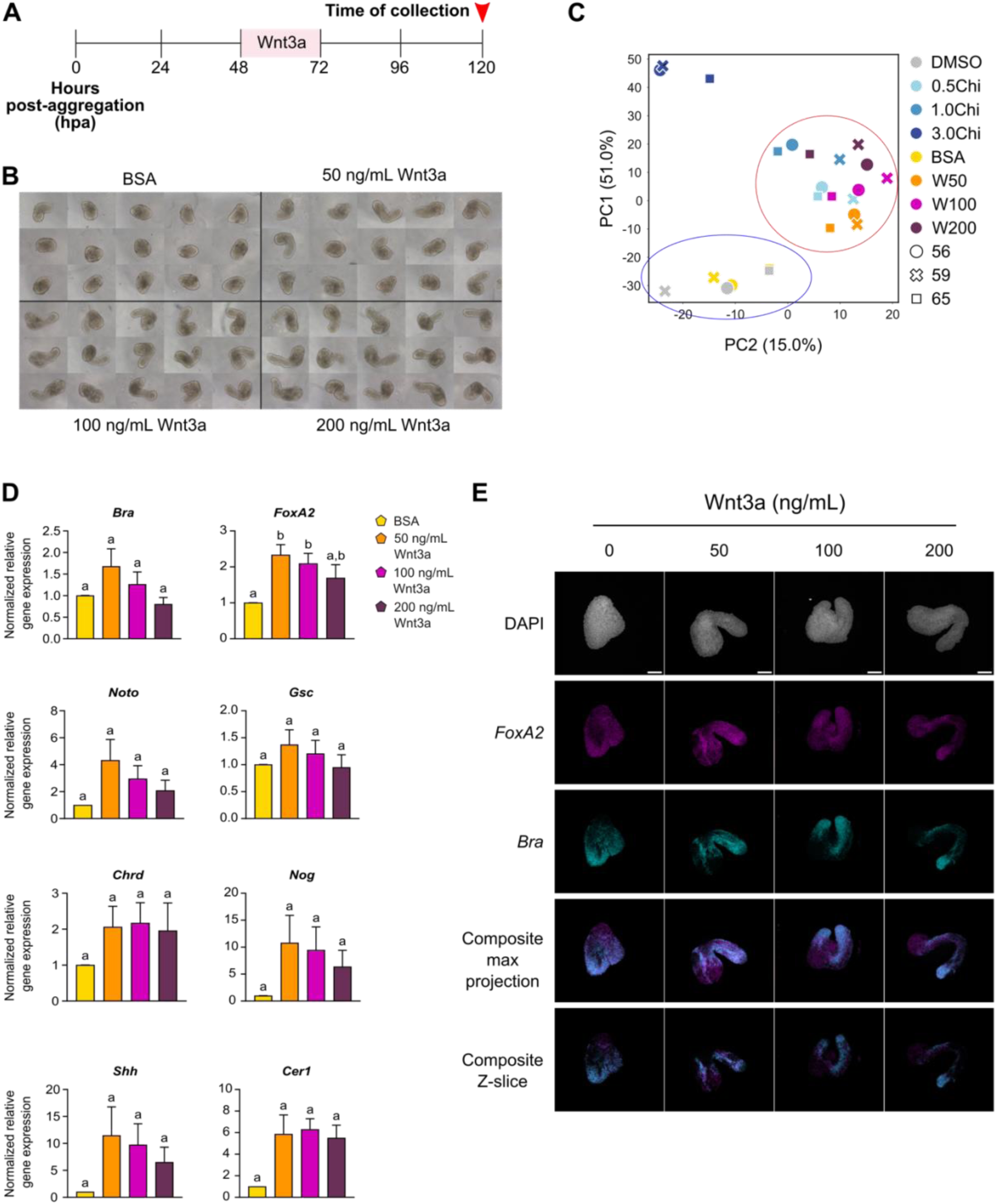
Notochord-like cells are present in 120-hour gastruloids treated with all doses of Wnt3a between 48 to 72 hpa. **(A)** Schematic diagram of the experimental timeline of the RNA seq, RT-qPCR and HCR data. At 48 hpa, aggregates were treated with various doses of Wnt3a (BSA vehicle, 50, 100, or 200 ng/mL) for 24 hours. Gastruloids were collected at 120 hpa and processed for downstream analysis. **(B)** Bright-field images of Wnt3a-treated gastruloids. **(C)** Batch-corrected PCA plot of the RNA-seq data from gastruloids treated with vehicle or various concentrations of Chiron or Wnt3a. Data points of different experiments (experiment numbers 56, 59 and 65) are identified by the different geometric shapes. Blue circle shows the clustering of control samples. Red circle shows the clustering of Wnt3a-treated samples with 0.5 and 1.0 μM Chiron-treated samples. **(D)** RT-qPCR analysis of the mRNA levels of notochord-related genes: *Bra* (n=6), *FoxA2* (n=6), *Noto* (n=6), *Gsc* (n=3), *Chrd* (n=3), *Nog* (n=6), *Shh* (n=6) and *Cer1* (n=3). Gene expression was normalized to the housekeeping genes *Atp5pb* and *Hmbs*. Bar graphs summarize the results of three to six independent experiments (mean ± SEM). Bars with different letters are statistically different from one another as determined by one-way ANOVA followed by Tukey’s post-hoc test (p<0.05). **(E)** HCR staining of *FoxA2* (magenta) and *Bra* (cyan) mRNA expression (n=1). DAPI was used to visualize chromatin (grey). Images are maximum intensity projections of confocal microscopy images of a representative gastruloid, unless specified otherwise. Scale bars = 200 μm.

All samples treated with Wnt3a clustered together and with 0.5 and 1.0 μM Chiron-treated samples on the PCA plot, and none of them clustered with 3.0 μM Chiron-treated samples (Fig.4C, red circle). Pairwise DEG analysis also revealed high similarity in the transcriptomic profiles between the Wnt3a-treated gastruloids. Several GO terms identified in the Chiron dose analysis, such as spinal cord development and neural tube patterning, were also enriched in the Wnt3a dose analysis (data not shown). Interestingly, in the Wnt3a-treated samples, notochord- or sonic hedgehog signalling-related genes were not identified as DEGs, except for *Suppressor of fused homolog* (*Sufu*). Thus, varying the Wnt3a dose did not significantly alter notochord-related gene expression. It should be noted that our RNA-seq data indicated that Wnt3a-treated samples were more susceptible to inter-experimental variability than Chiron-treated samples; Wnt3a-treated samples exhibited a strong batch effect in the third biological replicate and divergent notochord-related gene expression profiles while Chiron-treated samples showed similar notochord-related gene expression profiles across the three biological replicates.

We further validated the impact of Wnt3a treatment on eight notochord-related genes with RT-qPCR analysis. Relative to BSA, Wnt3a treatment led to an overall increasing trend in expression of these genes (Fig.4D). However, there was also a decreasing trend in mRNA expression with increasing Wnt3a concentrations for several genes (Fig.4D). Of note, the expression of these genes was not significantly altered in RT-qPCR, consistent with the RNA-seq data, except for *FoxA2*. The lack of statistical significance is likely due to high inter-experimental variability.

To visualize the spatial distribution of notochord-like cells, we performed HCR on 120-hour Wnt3a-treated gastruloids. All treatment groups of the Wnt3a dose experiment expressed high *Bra* and *FoxA2* mRNA levels (Fig.4E). The gastruloid morphology and gene expression patterns in BSA-treated controls were similar to DMSO-treated samples, showing signs of elongation with broad *FoxA2* and *Bra* expression (Fig.4E). In the presence of 50 to 200 ng/mL Wnt3a, gastruloids exhibited elongated morphologies similar to 0.5 and 1.0 μM Chiron-treated groups, with an anterior *FoxA2*+/*Bra*- region and a mid-posterior *FoxA2*+/*Bra*+ region (Fig.4E). These data indicate that substantial amounts of notochord-like cells are present in all treatment groups of the Wnt3a experiment and the Wnt3a concentration does not have as significant an effect on notochord-related gene expression, as does Chiron.

### Gastruloids sequentially upregulate gastrulation-, primitive streak-, and notochord-related genes

In the developing embryo, the initiation of gastrulation leads to the formation of the primitive streak and ultimately the notochord, in a temporal manner (Muhr et al., 2025). As notochord-like cells were present in Chiron-treated gastruloids, we investigated if gastruloids expressed these genes in a sequential manner. Time course RT-qPCR analysis was performed on RNA that was collected from gastruloids, treated with varying Chiron concentrations (Fig.5A). *Nodal*, *Eomes*, *Wnt3*, *Gsc*, *Bra* and *FoxA2* were chosen as gastrulation and primitive streak markers (Brennan et al., 2001; Conlon et al., 1994; Liu et al., 1999); *Wnt3a* was chosen as a late gastrulation marker (Takada et al., 1994); *Noto*, *Chrd*, *Cer1*, *Nog* and *Shh* were chosen as notochord markers (Anderson et al., 2002; Ang & Rossant, 1994; Bachiller et al., 2000; Ben Abdelkhalek et al., 2004; Biben et al., 1998; Weinstein et al., 1994). Of note, *Bra* and *FoxA2* are also notochord-related markers (Ang & Rossant, 1994; Herrmann, 1991; Weinstein et al., 1994; V. Wilson et al., 1995).

**Figure 5.**
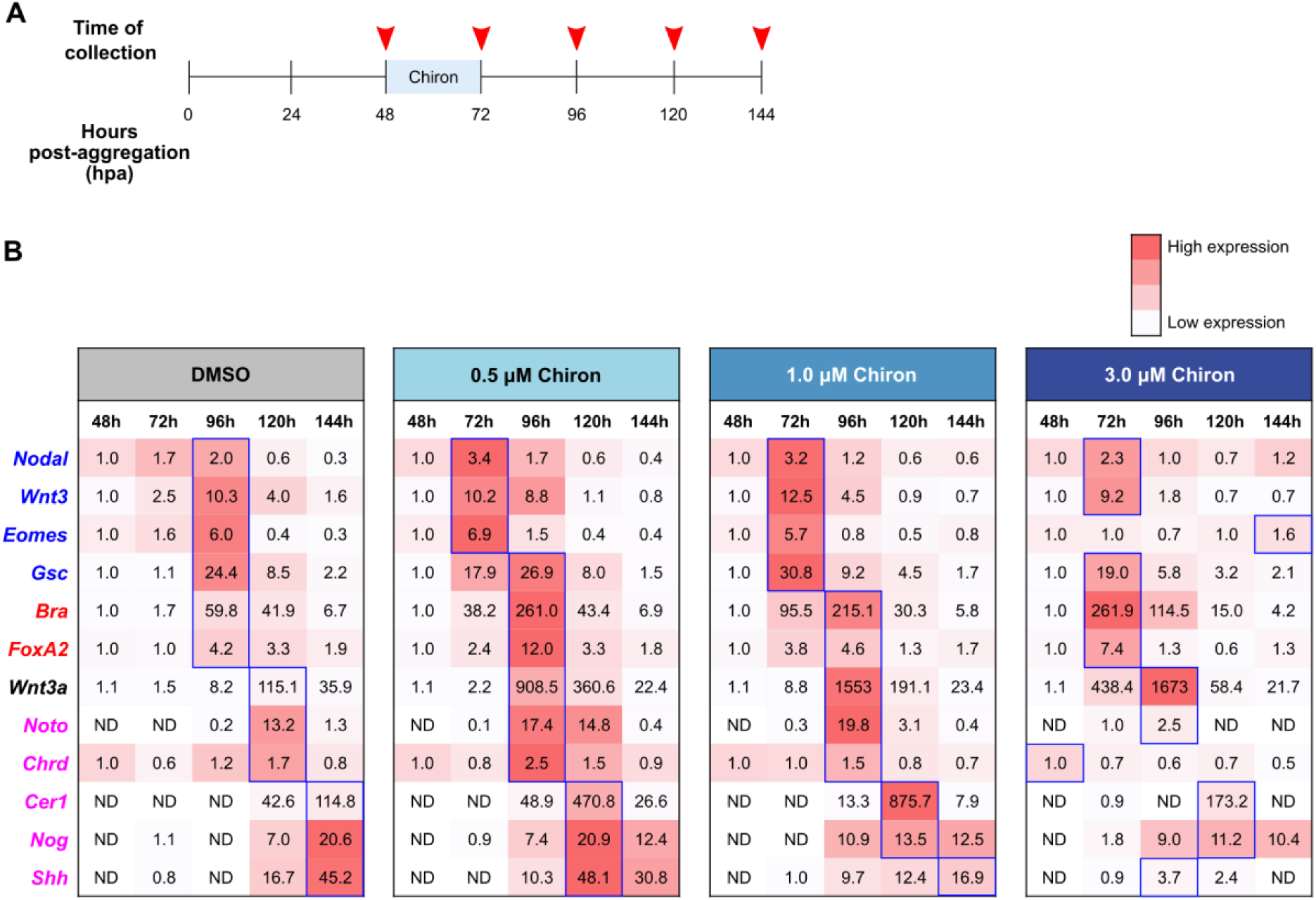
Temporal upregulation of gastrulation-, primitive streak-, late gastrulation-, and notochord-related genes in gastruloids treated with various doses of Chiron. **(A)** Schematic diagram of the experimental timeline of the time course RT-qPCR analysis. Aggregates were treated with various doses of Chiron between 48 to 72 hpa. RNA was extracted every 24 hours between 48 to 144 hpa, as indicated by the red arrowheads, and gene expression was quantified with RT-qPCR. **(B)** Heatmaps showing relative gene expression over time in DMSO, 0.5, 1.0, or 3.0 μM Chiron-treated gastruloids. Gastrulation and primitive streak markers were coloured in blue or red. Genes indicated in red were also related to the notochord. Late gastrulation marker was coloured in black, while notochord-related markers were coloured in pink. Gene expression was normalized to the housekeeping genes *Atp5pb* and *Hmbs*. The gene expression was relative to its expression at 48 hpa, or at the earliest time point at which reliable expression was detected. The values are the mean of three independent experiments and the blue boxes indicate peak gene expression within the sample.

A sequential gene upregulation was observed in DMSO controls (Fig.5B). Gastrulation and primitive streak markers peaked first, at 96 hpa, while the late gastrulation marker *Wnt3a* and some notochord markers, such as *Noto* and *Chrd*, peaked at 120 hpa (Fig.5B). The remaining notochord-related genes, such as *Cer1*, *Nog* and *Shh*, peaked at 144 hpa (Fig.5B). Increasing the dose of Chiron treatment tended to accelerate the peak gene expression by 24 hours compared to controls (Fig.5B). All doses of Chiron induced earlier peak *Nodal* and *Wnt3* expression, which are essential for gastrulation in embryos (Fig.5B)(Conlon et al., 1994; Liu et al., 1999). Low (0.5 μM) Chiron treatment led to earlier peak expression of all genes examined, except for some primitive streak markers, *Gsc*, *Bra* and *FoxA2*; however, relative to DMSO controls, there was higher expression of these genes at 72 hpa (Fig.5B). Intermediate (1.0 μM) Chiron treatment induced earlier peak *Gsc* expression; the rest of the gene expression pattern was closely similar to 0.5 μM Chiron (Fig.5B). Lastly, high (3.0 μM) Chiron treatment induced earlier peak *Bra* and *FoxA2* expression (Fig.5B). Together, these data demonstrate that gastruloids can activate the cascade of gene expression of the primitive streak in a sequential manner, similar to that observed in the embryo. This occurs even in the absence of Chiron and the addition of Chiron tends to accelerate the peak gene expression by 24 hours.

### Positive correlation between *Eomes* and *Noto* expression in gastruloids

The time course data also revealed that *Eomes* and several notochord-related genes, including *Noto*, exhibited differential Chiron dose-dependent responses (Fig.5B). Treatment with 0.5 and 1.0 μM Chiron tended to accelerate the peak expression of these genes by 24 hours, relative to control (Fig.6B). In contrast, a higher dose of 3.0 μM Chiron suppressed the expression of *Eomes* and several notochord-related genes (Fig.6B). Interestingly, peak *Eomes* expression consistently occurred 24 hours before peak *Noto* expression in control, 0.5 μM, and 1.0 μM Chiron treatment groups and both genes were suppressed in 3.0 μM Chiron, suggesting that *Eomes* expression may be necessary for *Noto* expression (Fig.6B).

**Figure 6.**
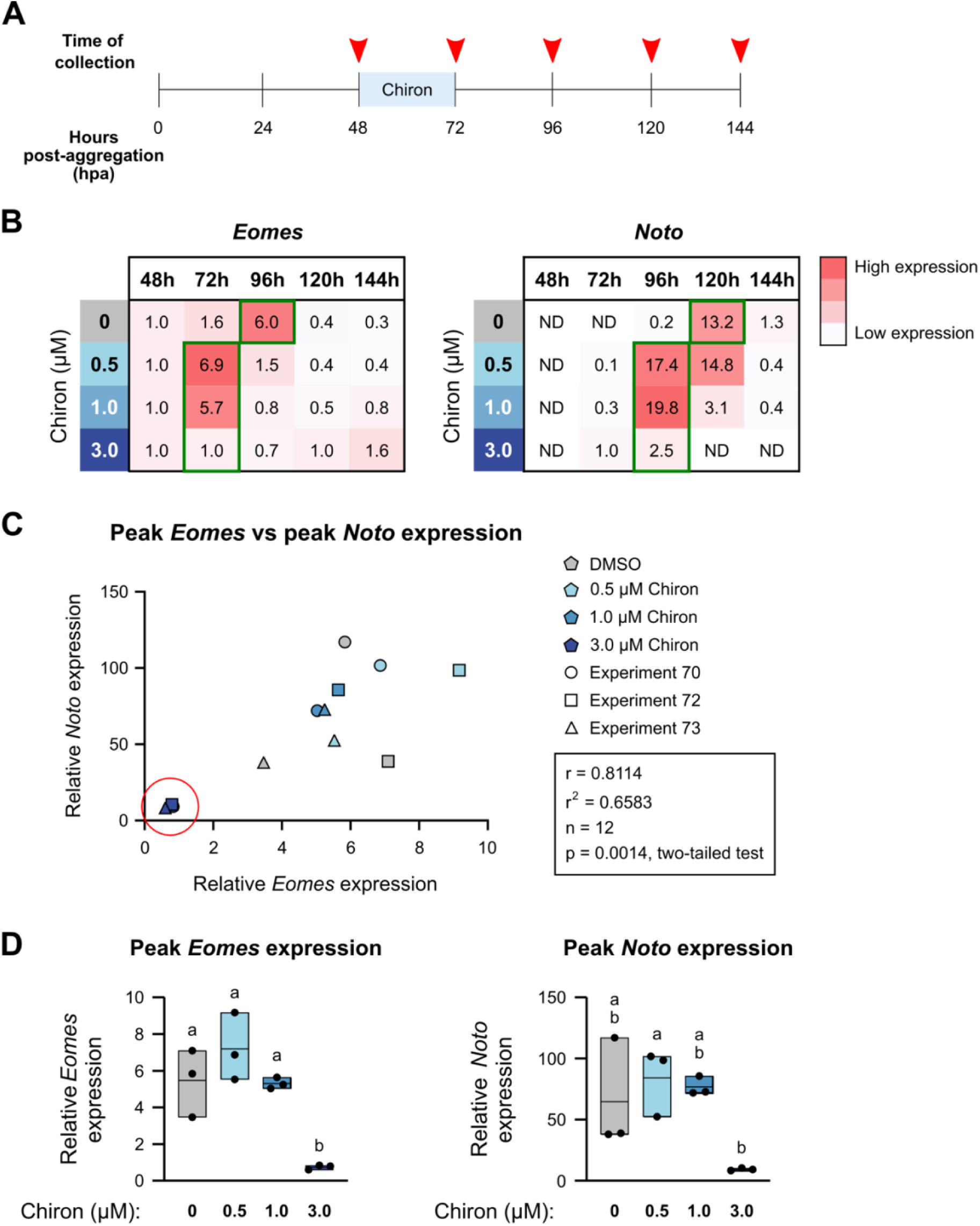
Strong positive correlation between *Eomes* and *Noto* gene expression in gastruloids treated with various concentrations of Chiron. (A) Schematic diagram of the experimental timeline. Aggregates were treated at 48 hpa with varying doses of Chiron (DMSO for 0 μM) for 24 hours. RNA was collected every 24 hours between 48 to 144 hpa and gene expression was analysed by RT-qPCR. **(B)** Heatmaps showing *Eomes* and *Noto* mRNA levels over time in gastruloids treated with various concentrations of Chiron. Gene expression was normalized to the housekeeping genes *Atp5pb* and *Hmbs* and was expressed relative to the levels detected at 48 hpa or at the earliest time point at which reliable expression was detected. The values shown in the heatmap are the average gene expression of three independent experiments. Green boxes highlight the values used to generate the scatter plot. ND = not detected. **(C)** Scatter plot of peak *Eomes* and *Noto* mRNA levels in gastruloids treated with varying concentrations of Chiron. *Eomes* and *Noto* mRNA levels at 96 and 120 hpa, respectively, were used for controls, and at 72 and 96 hpa, respectively, for all Chiron-treated groups. Gene expression was normalized to the housekeeping gene *Atp5pb*. The normalized expression levels of each sample from three independent experiments (Experiments 70, 72 and 73), identified by the different geometric shapes, were plotted individually. The red circle shows the clustering of the 3.0 μM Chiron-treated samples. A two-tailed Pearson correlation analysis indicated a significant, positive correlation between *Eomes* and *Noto* expression. **(D)** Box plots showing the variability of peak *Eomes* or *Noto* mRNA expression in each treatment condition. The solid line within the box indicates the average of three independent experiments. Boxes with different letters are statistically different from one another as determined by one-way ANOVA followed by Tukey’s post-hoc test (p<0.05).

To determine if there was a relationship between *Eomes* and *Noto*, a scatter plot (Fig.6C) was generated using their peak expression levels (Fig.6B, green box). Although the highest *Eomes* mRNA level was detected at 144 hpa in 3.0 μM Chiron-treated gastruloids, this was not significantly different from its expression at 72 hpa, which was used for the scatter plot (data not shown). The scatter plot revealed that samples with higher *Eomes* expression also expressed higher *Noto* mRNA and Pearson correlation analysis revealed a strong, significant, positive correlation between *Eomes* and *Noto* mRNA levels, with an r-value of 0.81 and p-value of 0.0014 (Fig.6C). Samples treated with 3.0 μM Chiron consistently expressed the lowest levels of both *Eomes* and *Noto*, suggesting that high Wnt signalling suppressed the expression of both genes (Fig.6C,D). As mentioned previously, 0.5 and 1.0 μM Chiron-treated gastruloids upregulated both *Eomes* and *Noto* mRNA 24 hours earlier than controls (Fig.6B).

The dispersion of DMSO- and 0.5 μM Chiron-treated samples on the scatter plot suggested high inter-experimental variability of these treatment groups, while 1.0 and 3.0 μM Chiron-treated samples exhibited tight clustering (Fig.6C). This was confirmed by visualizing the sample dispersions of each condition with box-and-whisker diagrams (Fig.6D). Highest average peak *Eomes* and *Noto* mRNA levels were observed in 0.5 μM Chiron treatment groups; of note, both *Eomes* and *Noto* levels were significantly elevated in 0.5 versus 3.0 μM Chiron-treated groups whereas only *Eomes* expression was significantly higher in DMSO- or 1.0 μM Chiron- versus 3.0 μM Chiron-treated gastruloids (Fig.6D). These findings suggest that 0.5 μM Chiron treatment is the optimal concentration for inducing *Eomes* and *Noto* expression in gastruloids among the Chiron concentrations examined.

To determine whether there was a relationship between the peak expression of *Eomes* and other anterior primitive streak- and notochord-related genes, including *Gsc*, *Bra*, *FoxA2*, *Chrd*, *Cer1*, *Nog*, and *Shh*, Pearson correlation analyses were performed (Table S1A). The expression of all genes, except for *Bra*, positively correlated with *Eomes* expression. *Gsc*, *FoxA2*, *Cer1*, and *Nog* showed weak to moderate, insignificant, positive correlations with *Eomes*, while *Chrd* and *Shh* expression levels showed strong, significant, positive correlations with *Eomes* expression (Table S1A). In contrast, a weak, insignificant, negative correlation was observed between peak *Eomes* and *Bra* expression (Table S1A).

We also calculated the Pearson correlation coefficients to examine the relationship between the peak expression level of *Noto* and anterior primitive streak- and notochord-related genes (Table S1B). All genes exhibited a positive correlation with *Noto*, with the exception of *Bra*. Albeit insignificant, *Gsc*, *FoxA2*, *Cer1*, *Nog*, and *Shh* exhibited moderate positive correlations with *Noto* mRNA levels (Table S1B). A strong, significant, positive correlation was observed between *Noto* and *Chrd*, while the correlations between *Noto* and *Nog* or *Shh* were close to significance (p = 0.07 and 0.10, respectively) (Table S1B). Similar to *Eomes* versus *Bra* expression, a weak, insignificant, negative correlation was observed between peak *Noto* and *Bra* expression (Table S1B).

Overall, the data examining the relationships between peak gene expressions demonstrate a strong, significant, positive correlation between *Eomes* and *Noto* and a trend for positive associations between the expression of *Eomes* or *Noto* with other notochord-related genes, except for *Bra*. Overall, this finding suggests a relationship between *Eomes* and notochord formation in gastruloids.

### *Eomes* expression exhibits a biphasic response to the level of Wnt signalling

Treating gastruloids with low (0.5 or 1.0 μM) Chiron doses from 48 to 72 hpa induced earlier peak *Eomes* expression at 72 hpa, compared to peak expression at 96 hpa in DMSO controls (Fig.6B). Treatment with a high dose (3.0 μM) of Chiron inhibited *Eomes* expression at all time points examined (Fig.6B). The immediate upregulation and suppression of *Eomes* mRNA post-treatment with low and high doses of Chiron, respectively, suggest that the level of Wnt signalling activation between 48 to 72 hpa may differentially modulate *Eomes* levels at 72 hpa.

Earlier, we showed that the expression of *Bra* positively correlated with the dose of Chiron at 72 hpa (Fig.1B). Using the level of *Bra* expression as a readout for the level of Wnt signalling, we explored the relationship between the level of Wnt signalling and *Eomes* expression at 72 hpa in the Chiron concentration RT-qPCR time course experiments (Fig.7). Biological replicates (Experiments 70, 72, and 73) are discussed separately to demonstrate that the relationship between *Eomes* expression and the level of Wnt signalling is consistent across experiments.

**Figure 7.**
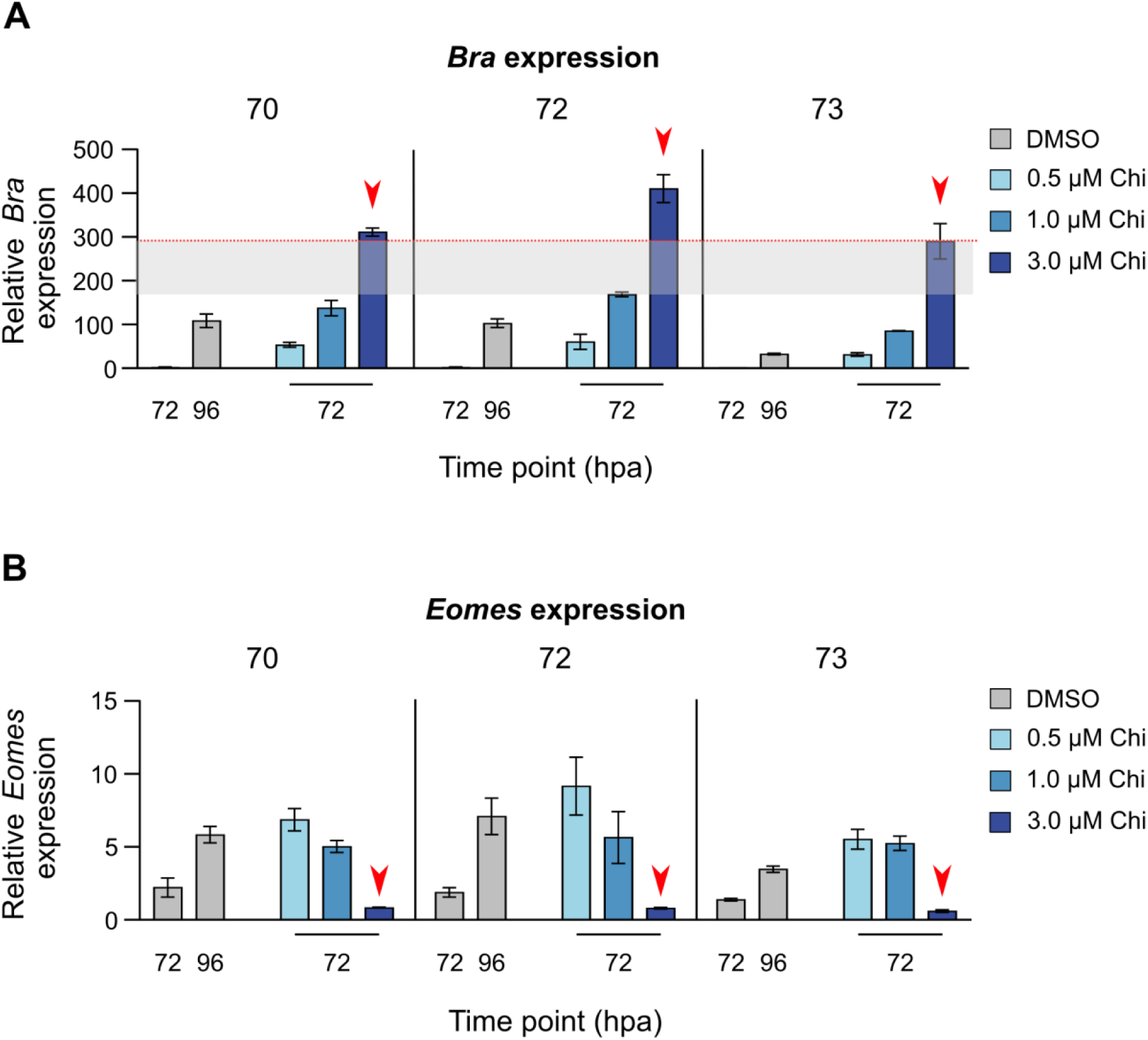
The dose of Chiron exhibits a linear relationship with *Bra* mRNA levels and a biphasic relationship with *Eomes* gene expression at 72 hpa. Relative (A) *Bra* and (B) *Eomes* mRNA expressions in aggregates, treated with various doses of Chiron between 48 to 72 hpa. Gene expression was quantified with RT-qPCR and normalized to the housekeeping gene *Atp5pb*. The numbers above the bar graphs signify the experiment number (70, 72 and 73). Bar graphs represent the mean ± SD. The red arrowheads point to the 3.0 μM Chiron groups, which express the **(A)** highest *Bra* and **(B)** lowest *Eomes* levels. The grey shaded area in **(A)** indicates the range within which the potential Wnt signalling threshold lies, between the maximum level of *Bra* induced by 1.0 μM Chiron and minimum level of *Bra* induced by 3.0 μM Chiron. The red dotted line in **(A)** represents the minimum level of *Bra* expression induced by 3.0 μM Chiron, at which effective *Eomes* suppression is observed.

*Bra* expression increased in a Chiron concentration-dependent manner at 72 hpa, leading to the lowest levels in DMSO controls, intermediate levels in 0.5 and 1.0 μM Chiron-treated groups, and highest levels in 3.0 μM Chiron-treated samples in all three experiments (Fig.7A). *Eomes* expression increased in 0.5 and 1.0 μM Chiron-treated samples at 72 hpa, relative to control (Fig.7B). Thus, *Eomes* expression was low when Wnt signalling was at baseline and *Eomes* expression increased with moderate Wnt signalling. On the other hand, *Eomes* expression was suppressed to below baseline levels at 72 hpa in 3.0 μM Chiron-treated samples, in the presence of high Wnt signalling (Fig.7B, red arrowheads). These findings were consistent across three independent experiments. Overall, the results indicate that *Eomes* expression exhibits a biphasic response to the level of Wnt signalling, with moderate levels of Wnt promoting and high levels of Wnt inhibiting *Eomes* at 72 hpa. Although it is difficult to ascertain the exact threshold of Wnt signalling above which strong *Eomes* suppression is observed, it likely occurs between the *Bra* levels observed in 1.0 and 3.0 μM Chiron-treated samples. Thus, a potential *Eomes*-inhibitory threshold range may be present between 1.0 and 3.0 μM Chiron, which contains a threshold that triggers *Eomes* suppression by Wnt signalling. To tentatively define this range, the region between the maximum level of *Bra* expression induced by 1.0 μM Chiron and minimum level induced by 3.0 μM Chiron is shaded in grey (Fig.7A). The minimum level of *Bra* expression induced by 3.0 μM Chiron, at which effective *Eomes* inhibition was observed, is marked with a red dotted line (Fig.7A).

We also examined the effect of endogenous Wnt signalling on *Eomes* expression. The time course experiments showed that DMSO controls exhibited an increase in *Bra* from 72 to 96 hpa, to levels comparable to the *Bra* levels observed in 0.5 or 1.0 μM Chiron-treated samples at 72 hpa (Fig.7A), indicating that there was an increase in endogenous Wnt signalling over time to moderate levels in controls. In line with *Bra* upregulation, *Eomes* expression in vehicle-treated gastruloids increased from 72 to 96 hpa, leading to peak *Eomes* mRNA levels at 96 hpa, which were comparable to the levels observed at 72 hpa in 0.5 and 1.0 μM Chiron-treated groups (Fig.7B). Thus, the findings suggest that vehicle-treated gastruloids have endogenous Wnt signalling, which increases over time to moderate levels at 96 hpa, concurrent with peak *Eomes* expression.

### Chiron concentration time course experiment with homemade media

The three experiments discussed above were performed with commercial N2B27 media. Experiment 84, the fourth replicate of the Chiron concentration time course experiment, was performed using homemade N2B27 media instead of commercial N2B27 media. Expression levels of *Eomes*, *Noto*, and *Bra* were examined by RT-qPCR to assess the effect of changing the media. Consistent with commercial media experiments, a strong positive correlation was observed between peak *Eomes* and *Noto* expression in samples of the homemade media experiment, with a Pearson correlation coefficient (r) of 0.9166 and p-value of 0.0834 (Fig.8A). The correlation was only close to significance due to the low number of samples.

**Figure 8.**
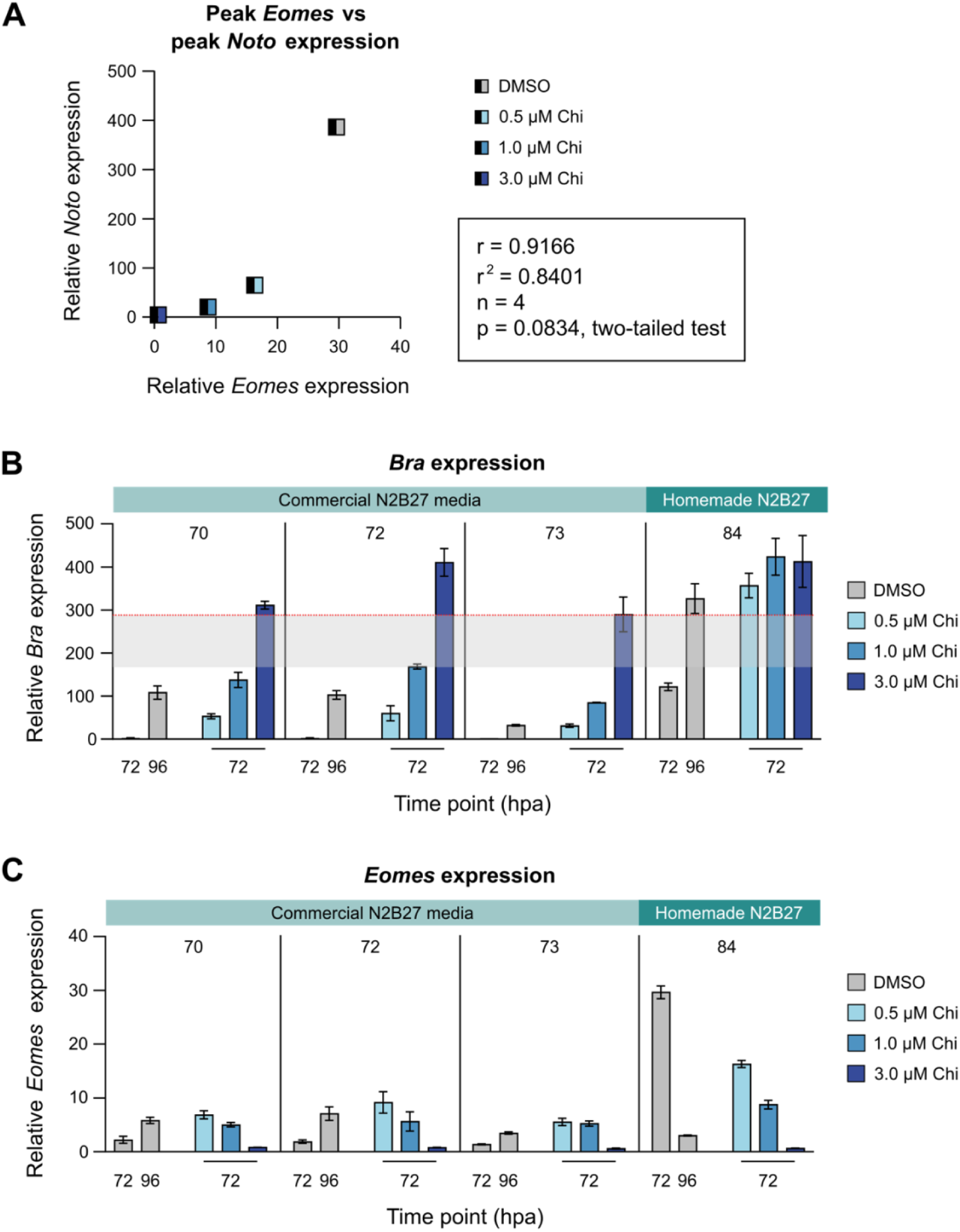
Threshold limit of Wnt signalling regulates *Eomes* expression levels. Aggregates were cultured in commercial (Experiments 70, 72 and 73) or homemade N2B27 media (Experiment 84) and treated with varying doses of Chiron (0, 0.5, 1.0, or 3.0 μM) between 48 to 72 hpa. Relative gene expression was quantified by RT-qPCR analysis. **(A)** Scatter plot of peak *Eomes* and *Noto* expression levels in gastruloids treated with various concentrations of Chiron in homemade media (Experiment 84). Gene expression was normalized to the housekeeping gene *Atp5pb.* A two-tailed Pearson correlation analysis indicated a statistically insignificant positive correlation between *Eomes* and *Noto* expression. Bar graphs of relative **(B)** *Bra* and **(C)** *Eomes* mRNA levels. *Bra* and *Eomes* gene expression levels were examined at 72 and 96 hpa in vehicle-treated samples, and at 72 hpa in 0.5, 1.0, or 3.0 μM Chiron-treated gastruloids for all experiments. Gene expression was normalized to the housekeeping gene *Atp5pb*. Bar graphs represent the mean ± SD. The grey shaded area in **(B)** indicates the range within which the potential Wnt signalling threshold lies, between the maximum level of *Bra* induced by 1.0 μM Chiron and minimum level of *Bra* induced by 3.0 μM Chiron in experiments performed with commercial media. The red dotted line in **(B)** represents the minimum level of *Bra* expression induced by 3.0 μM Chiron in commercial media, at which effective *Eomes* suppression is observed. Data from four independent experiments, identified by the experiment numbers 70, 72, 73 and 84 on the top, are presented separately on the graph.

Interestingly, there was a conspicuous negative relationship between the dose of treatment and the expression of the two genes in the homemade media experiment; highest expression levels of *Eomes* and *Noto* were observed in control, both of which decreased with increasing doses of Chiron treatment (Fig.8A). Lowest *Eomes* and *Noto* mRNA levels were detected in 3.0 μM Chiron-treated gastruloids, consistent with the pattern observed in commercial media experiments (Fig.6C,8A). Thus, there was a positive correlation between *Eomes* and *Noto* expression and the levels of both genes inversely correlated with the dose of Chiron treatment in Experiment 84.

We subsequently investigated the level of *Bra* expression in these samples at 72 hpa and compared the levels to those of commercial media experiments, to determine whether above *Eomes*-inhibitory *Bra* levels were present in samples exhibiting *Eomes* suppression. First, relative to the *Bra* levels in controls of commercial media experiments, *Bra* expression was substantially higher in DMSO-treated gastruloids of Experiment 84 at 72 hpa (Fig.8B). The level of *Bra* at 72 hpa in the DMSO-treated group of Experiment 84 was comparable to or higher than the moderate levels observed in the DMSO controls at 96 hpa, or 0.5 and 1.0 μM Chiron at 72 hpa of the commercial media (Fig.8B), suggesting that the baseline level of *Bra* detected in Experiment 84 corresponded to moderate levels of endogenous Wnt signalling of the commercial media experiments. Moreover, while endogenous *Bra* levels at 96 hpa increased over time to moderate, below-threshold levels in the controls of commercial media experiments, *Bra* expression increased to above-threshold levels in homemade media (Fig.8B).

There were also differences in *Bra* upregulation in response to Chiron treatment between commercial and homemade media. In commercial media, *Bra* expression increased in a Chiron concentration-dependent manner at 72 hpa, reaching above-threshold levels only in 3.0 μM Chiron-treated samples (Fig.8B). In homemade media, all doses of Chiron led to above-threshold *Bra* levels, comparable to 3.0 μM Chiron-induced levels in commercial media (Fig.8B). These levels were above the potential *Eomes*-inhibitory threshold (Fig.8B, shaded area/red dotted line) and suggestive of high Wnt signalling in these samples. Overall, the data at 72 hpa showed that moderate, below-threshold level of *Bra* mRNA was observed only in the vehicle-treated group, while high, above-threshold *Bra* expression levels were detected at all three doses of Chiron in homemade media.

From the previously determined relationship between the level of Wnt signalling and *Eomes* expression, we would predict that *Eomes* expression would be elevated in the vehicle-treated sample (*Bra* below threshold) and suppressed in the presence of all three doses of Chiron (*Bra* above threshold) at 72 hpa in homemade media. Indeed, at 72 hpa, the highest level of *Eomes* expression was observed in vehicle and all doses of Chiron suppressed *Eomes* levels in Experiment 84 (Fig.8C). Interestingly, while *Bra* upregulation did not show a Chiron concentration-dependent effect, *Eomes* decreased in a dose-dependent manner, with 0.5, 1.0, and 3.0 μM Chiron treatment suppressing *Eomes* expression by 45, 70, and 98%, respectively, relative to that of control at 72 hpa (Fig.8C).

Notably, as observed for *Bra* expression levels, higher endogenous baseline expression of *Eomes* in control was detected in homemade versus commercial media (Fig.8C). Furthermore, peak *Eomes* expression was higher and occurred 24 hours earlier at 72 hpa in the DMSO control in homemade media, compared to commercial media experiments (Fig.8C,9A-Di). These results suggest that there is a media-dependent effect on the endogenous expression levels of *Eomes* and *Bra* mRNA, as well as the timing of peak expression in certain conditions. Despite these differences, the findings from Experiment 84 overall support the presence of a potential threshold of Wnt signalling, indicated by *Bra* mRNA expression, beyond which *Eomes* expression is suppressed, rather than induced by Wnt signalling.

As mentioned above, there was a media-dependent effect on the timing of peak gene expression in certain treatment groups in homemade versus commercial media. Close examination of the temporal expression patterns of *Eomes*, *Bra*, and *Noto* mRNA revealed differential gene responses to DMSO, 0.5, and 1.0 μM Chiron treatments in homemade media (Experiment 84; Fig.9D) versus commercial media (Experiments 70, 72, and 73; Fig.9A-C). *Eomes* expression peaked in experiments with commercial media at 96 and 72 hpa in samples treated with DMSO and low doses (0.5 μM and 1.0 μM) of Chiron, respectively, while peak *Eomes* levels were observed at 72 hpa in all three treatment groups in homemade media (Fig.9A-Di). In commercial media, peak *Bra* expression was observed at 96 hpa in samples treated with control and low doses (0.5 and 1.0 μM) of Chiron; on the other hand, in homemade media, treatment with 0.5 and 1.0 μM Chiron accelerated peak *Bra* expression compared to control, from 96 to 72 hpa (Fig.9A-Dii). Lastly, *Noto* expression peaked at 120 and at 96 or 120 hpa in samples treated with DMSO and low doses (0.5 and 1.0 μM) of Chiron, respectively, in commercial media experiments (Fig.9A-Ciii). In Experiment 84 using homemade media, however, a clear peak *Noto* expression was only observed in vehicle-treated gastruloids at 96 hpa; a peak was not apparent in the Chiron treatment groups (Fig.9Diii).

**Figure 9.**
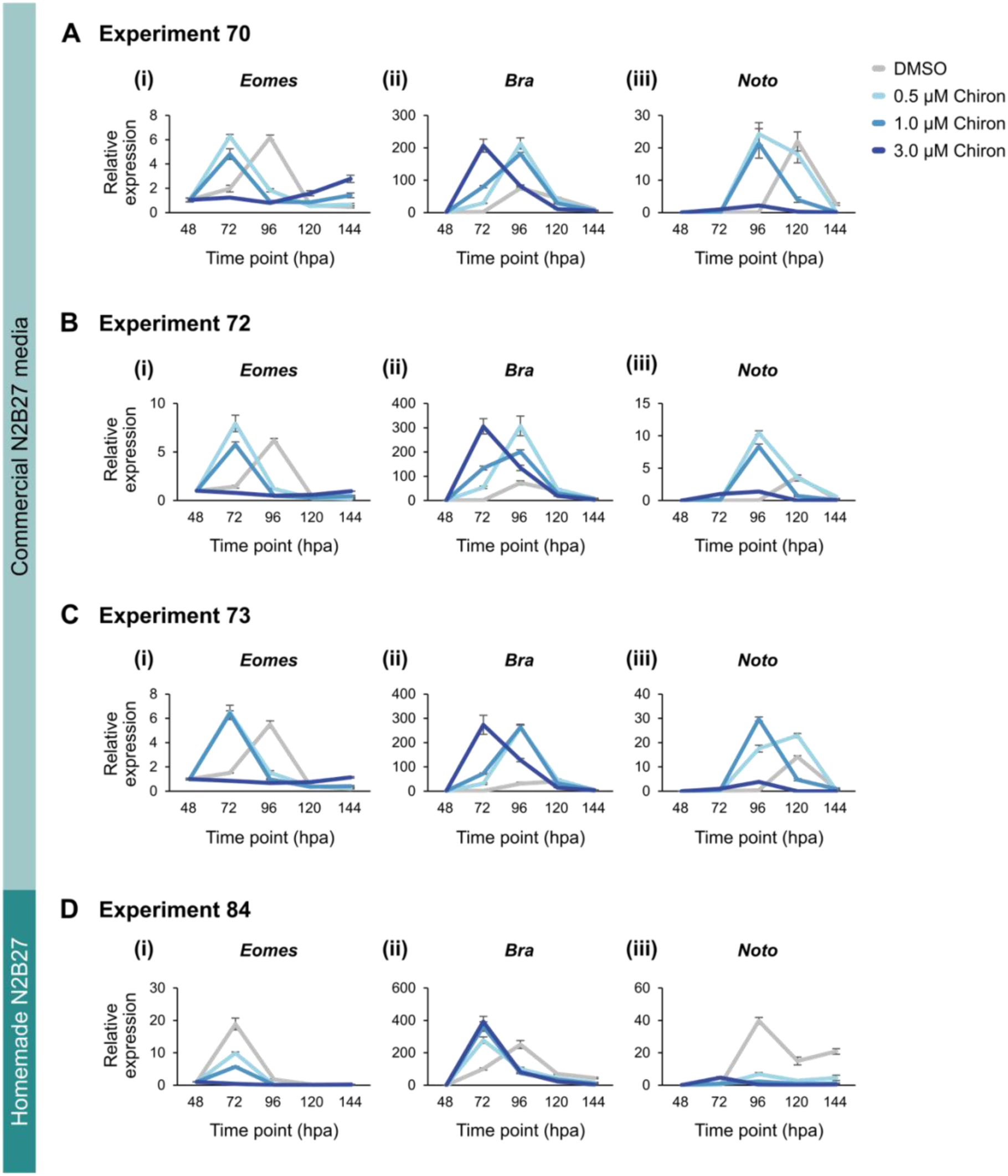
Temporal gene expression patterns of *Eomes*, *Bra* and *Noto* mRNA in four different Chiron concentration time course biological replicates, comparing commercial (A-C) versus homemade (D) N2B27 media. Aggregates were treated between 48 to 72 hpa with varying concentrations of Chiron. RNA was collected every 24 hours, between 48 to 144 hpa, and gene expression was analysed with RT-qPCR. Gene expression was normalized to the housekeeping genes *Atp5pb* and *Hmbs* (A-C) or *Atp5pb* (D). Line graphs show the relative (i) *Eomes*, (ii) *Bra*, and (iii) *Noto* mRNA levels over time (mean ± SD) in Experiments **(A)** 70, **(B)** 72, **(C)** 73 and **(D)** 84.

**Figure 10.**
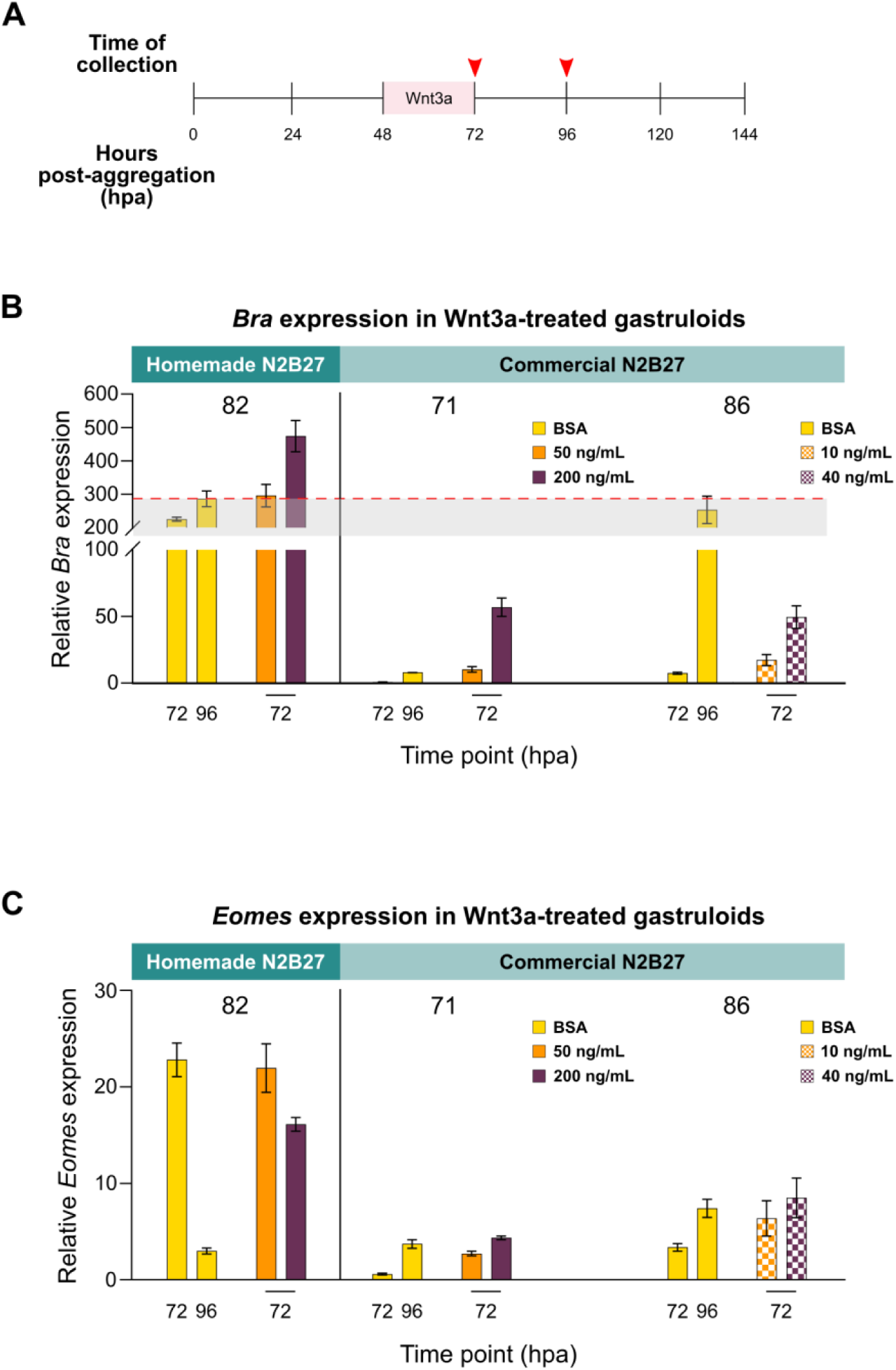
The level of Wnt signalling alters *Eomes* expression in Wnt3a-treated gastruloids. **(A)** Schematic diagram of the experimental timeline. Aggregates were treated between 48 to 72 hpa with varying doses of Wnt3a (0, 10, 40, 50, or 200 ng/mL). RNA was collected every 24 hours, between 48 to 144 hpa. Relative **(B)** *Bra* and **(C)** *Eomes* expression levels were examined with RT-qPCR at 72 hpa for all samples, and at 96 hpa for vehicle controls. Gene expression was normalized to the housekeeping gene *Atp5pb*. Data from three independent experiments (identified as Experiments 71, 82 and 86 at the top) were graphed. Bar graphs represent mean ± SD. The grey shaded area in **(B)** indicates the range within which the potential Wnt signalling threshold lies, previously identified in Fig.7. The red dotted line in **(B)** represents the minimum level of *Bra* expression induced by 3.0 μM Chiron in commercial media, at which effective *Eomes* suppression is observed (Fig.7).

### Moderate levels of Wnt signalling promote and high levels of Wnt signalling inhibit *Eomes* expression in Wnt3a-treated gastruloids

Since Chiron is a pharmacological Wnt agonist and its effects may be different from Wnt ligands, we also investigated whether the level of Wnt3a-mediated Wnt signalling alters *Eomes* expression. The concentrations of Wnt3a used for treatment ranged from 10 to 200 ng/mL. Two experiments were performed using 50 and 200 ng/mL Wnt3a (Experiments 71 and 82) and one experiment using 10 and 40 ng/mL Wnt3a (Experiment 86). Experiments 71 and 86 were conducted using commercial N2B27 media, while Experiment 82 was performed using homemade N2B27 media. To discern the immediate effect of Wnt3a treatment, *Eomes* and *Bra* mRNA levels were examined at 72 hpa for all treatment groups. In addition, as preliminary data of Experiment 71 indicated that peak *Eomes* expression was observed at 96 hpa in controls, *Eomes* and *Bra* mRNA levels were also examined at 96 hpa for controls. As in the previous section, *Bra* mRNA expression was used as a measure of Wnt signalling.

In Experiment 82, performed with homemade N2B27 media, gastruloids were treated with 0 (BSA), 50, or 200 ng/mL of Wnt3a. Treatment with BSA as a control resulted in high endogenous baseline expression of *Bra* mRNA at 72 hpa (Fig.10B). This level of *Bra* mRNA was within the previously defined range of potential *Eomes*-inhibitory threshold of Wnt signalling. Treatment with 50 ng/mL Wnt3a marginally increased *Bra* mRNA expression compared to BSA control at 72 hpa, resulting in the *Bra* level that reached the red dotted line (Fig.10B), which was equivalent to *Bra* levels of 3.0 μM Chiron-treated samples of commercial media experiments. Treatment with 200 ng/mL Wnt3a notably increased *Bra* expression versus control at 72 hpa, leading to above-threshold *Bra* expression (Fig.10B). In the control-treated group, expression of *Bra* mRNA further increased from 72 to 96 hpa and reached the red-dotted line (Fig.10B). Thus, at 72 hpa, *Bra* mRNA levels were within or above the *Eomes*-inhibitory-threshold range in all treatment groups of Experiment 82. As expected, highest *Eomes* gene expression was observed in BSA-treated gastruloids at 72 hpa, which expressed within-threshold levels of *Bra* at 72 hpa (Fig.10C). Rapid *Eomes* mRNA downregulation subsequently occurred in the control at 96 hpa (Fig.10C). Treatment with 50 ng/mL Wnt3a, in line with its weak effect on *Bra* upregulation, led to a minor decrease in *Eomes* compared to control at 72 hpa (Fig.10C). Relative to control, *Eomes* expression was notably suppressed in the presence of 200 ng/mL Wnt3a (Fig.10C).

Data from Experiment 71 and 86, performed with commercial media, show that Wnt3a treatments leading to moderate levels of Wnt signalling promote *Eomes* gene expression. In line with the previously described *Eomes* expression patterns in DMSO controls of Chiron concentration experiments, also performed with commercial media, peak *Eomes* expression in BSA controls occurred at 96 hpa in both experiments (Fig.11B,C). The presence of Wnt3a tended to accelerate peak *Eomes* expression by 24 hours to 72 hpa. As for *Bra* expression, the lowest levels of *Bra* were observed in BSA controls and treatment with Wnt3a upregulated *Bra* to below-threshold levels at 72 hpa in both experiments (Fig.10B).

In Experiment 71, samples were treated with vehicle, 50, or 200 ng/mL Wnt3a. *Bra* mRNA levels positively correlated with the concentration of Wnt3a at 72 hpa (Fig.10B). As expected in samples with below-threshold *Bra* levels, *Eomes* expression increased with the dose of Wnt3a treatment versus control at 72 hpa (Fig.10C). In the control-treated sample, *Bra* mRNA increased from 72 to 96 hpa, without reaching threshold levels and *Eomes* was upregulated from 72 to 96 hpa (Fig.10B,C).

Data from Experiment 86 exhibited a trend similar to that of Experiment 71. In Experiment 86, gastruloids were treated with vehicle, 10, or 40 ng/mL Wnt3a. Wnt3a dose-dependent increases in both *Bra* and *Eomes* expression levels were observed at 72 hpa (Fig.10B,C). In the control-treated sample, *Bra* was upregulated from 72 to 96 hpa, to a level within the potential threshold range, and *Eomes* mRNA also increased from 72 to 96 hpa (Fig.10B,C).

Overall, these data corroborate the previous findings in the Chiron concentration experiments and show that modulation of *Eomes* expression by the level of Wnt signalling is also apparent in Wnt3a-treated gastruloids. For below-*Eomes*-inhibitory-threshold *Bra* levels, *Eomes* expression is promoted by Wnt signalling. At above-threshold *Bra* levels, Wnt signalling suppresses *Eomes* expression.

Additionally, several interesting observations could be made by comparing the three Wnt3a concentration experiments. First, in vehicle-treated groups, peak *Eomes* expression was observed at 72 hpa in homemade media (Fig.11A), whereas peak *Eomes* expression occurred at 96 hpa in commercial media (Fig.11B,C). These observations were in agreement with previous findings of Chiron concentration experiments with homemade versus commercial media (Fig.9).

Secondly, high endogenous baseline levels of *Bra* and *Eomes* expression in BSA control at 72 hpa were observed in homemade media (Experiment 82) as opposed to commercial media (Experiments 71 and 86) (Fig.10B,10C). Moreover, there were differences in the baseline *Eomes* and *Bra* levels in the controls of Experiments 71 and 86, where two different lots of commercial media were used (Fig.10B,C). This suggests that, along with the differences arising from homemade versus commercial media, inter-lot variability among commercial media can also impact gene expression patterns in response to treatment.

Thirdly, higher concentrations of Wnt3a led to a dose-dependent increase in *Bra* expression at 72 hpa within the experiment; however, the level of *Bra* expression did not correlate with the dose of Wnt3a treatment between different experiments (Fig.10B). As previously described, samples were treated with 50 or 200 ng/mL Wnt3a in Experiment 71, and with 10 or 40 ng/mL Wnt3a in Experiment 86. At 72 hpa, *Bra* expression in 10 ng/mL Wnt3a-treated gastruloids of Experiment 86 (17.3 ± 4.1, mean ± SD) was close to that of 50 ng/mL Wnt3a-treated aggregates in Experiment 71 (10.3 ± 2.2); *Bra* expression in 40 ng/mL Wnt3a-treated aggregates of Experiment 86 (49.4 ± 8.3) was also similar to that of 200 ng/mL Wnt3a-treated gastruloids in Experiment 71 (56.8 ± 6.8) (Fig.10B). The lack of Wnt3a dose-dependent *Bra* upregulation between experiments may be due to the inter-lot variability of Wnt3a or inter-experimental variability in the baseline gene expression levels as well as in the responses to Wnt3a treatment in gastruloids.

### Homemade media experiments indicate Chiron-mediated *Eomes* suppression is stronger than that of Wnt3a

Direct comparison of the relative *Bra* and *Eomes* mRNA expression levels between Experiments 82 and 84, both performed with homemade media, indicated differences between Chiron- versus Wnt3a-mediated effects (Fig.12). While *Bra* expression was higher in 200 ng/mL Wnt3a-treated gastruloids in Experiment 82, compared to 0.5 μM Chiron-treated gastruloids in Experiment 84 (474.1 ± 47.0 versus 356.9 ± 28.5; mean ± SD), *Eomes* expression in 200 ng/mL Wnt3a-treated gastruloids was equivalent to that of the 0.5 μM Chiron-treated sample (16.1 ± 0.7 versus 16.3 ± 0.7) (Fig.12). Thus, *Eomes* mRNA suppression by Wnt3a treatment was less robust than that observed in response to Chiron treatment.

**Figure 11.**
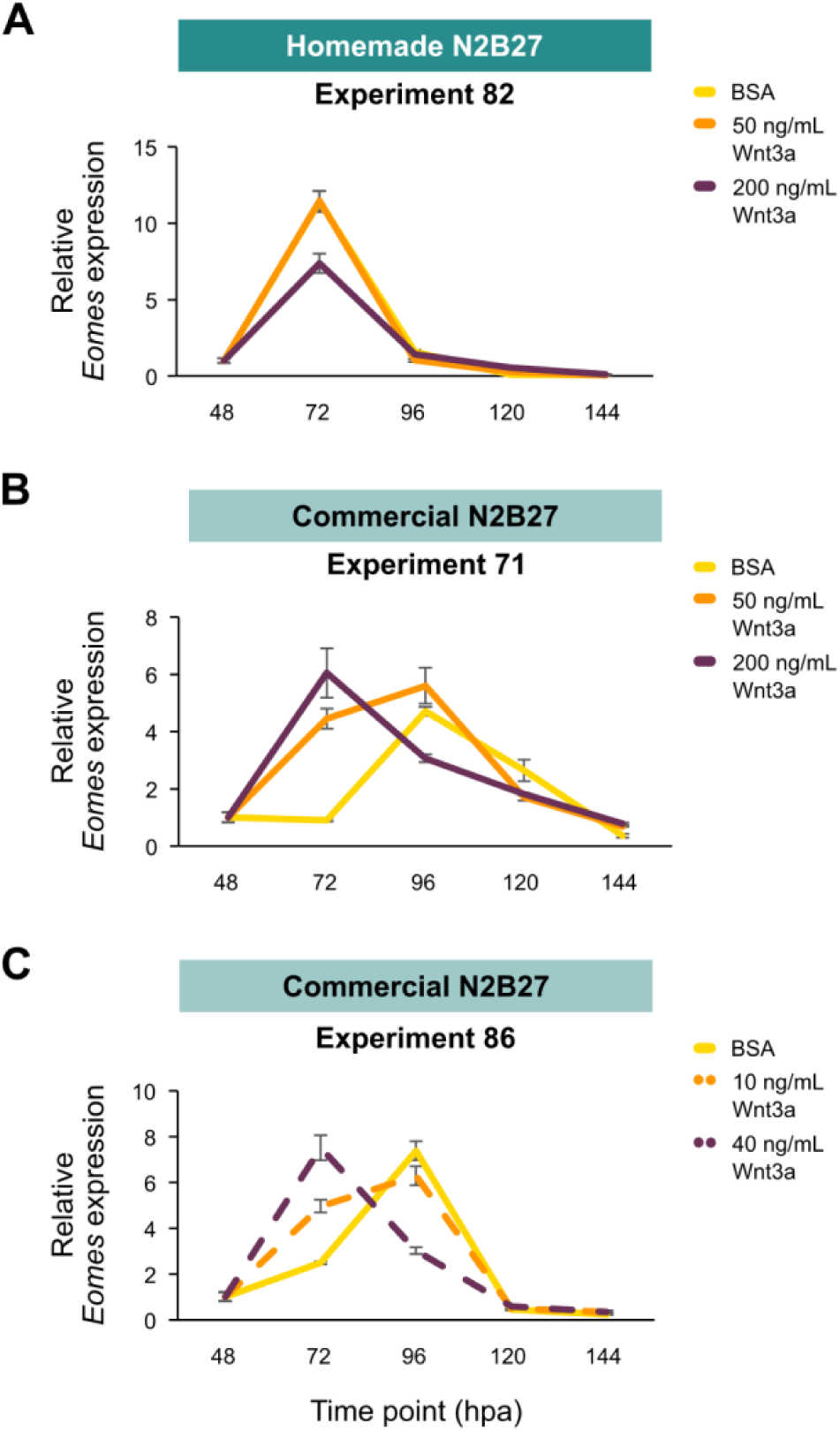
Temporal gene expression patterns of *Eomes* mRNA in three different Wnt3a concentration time course biological replicates comparing homemade (A) versus commercial (B, C) N2B27 media. Aggregates were treated for 24 hours at 48 hpa with varying concentrations of Wnt3a. RNA was collected every 24 hours, between 48 to 144 hpa, and the relative gene expression was analysed with RT-qPCR. Gene expression was normalized to the housekeeping gene *Atp5pb* (A, C) or *Atp5pb* and *Hmbs* (B). Line graphs show the relative *Eomes* mRNA levels over time (mean ± SD) in Experiments **(A)** 82, **(B)** 71 and **(C)** 86.

**Figure 12.**
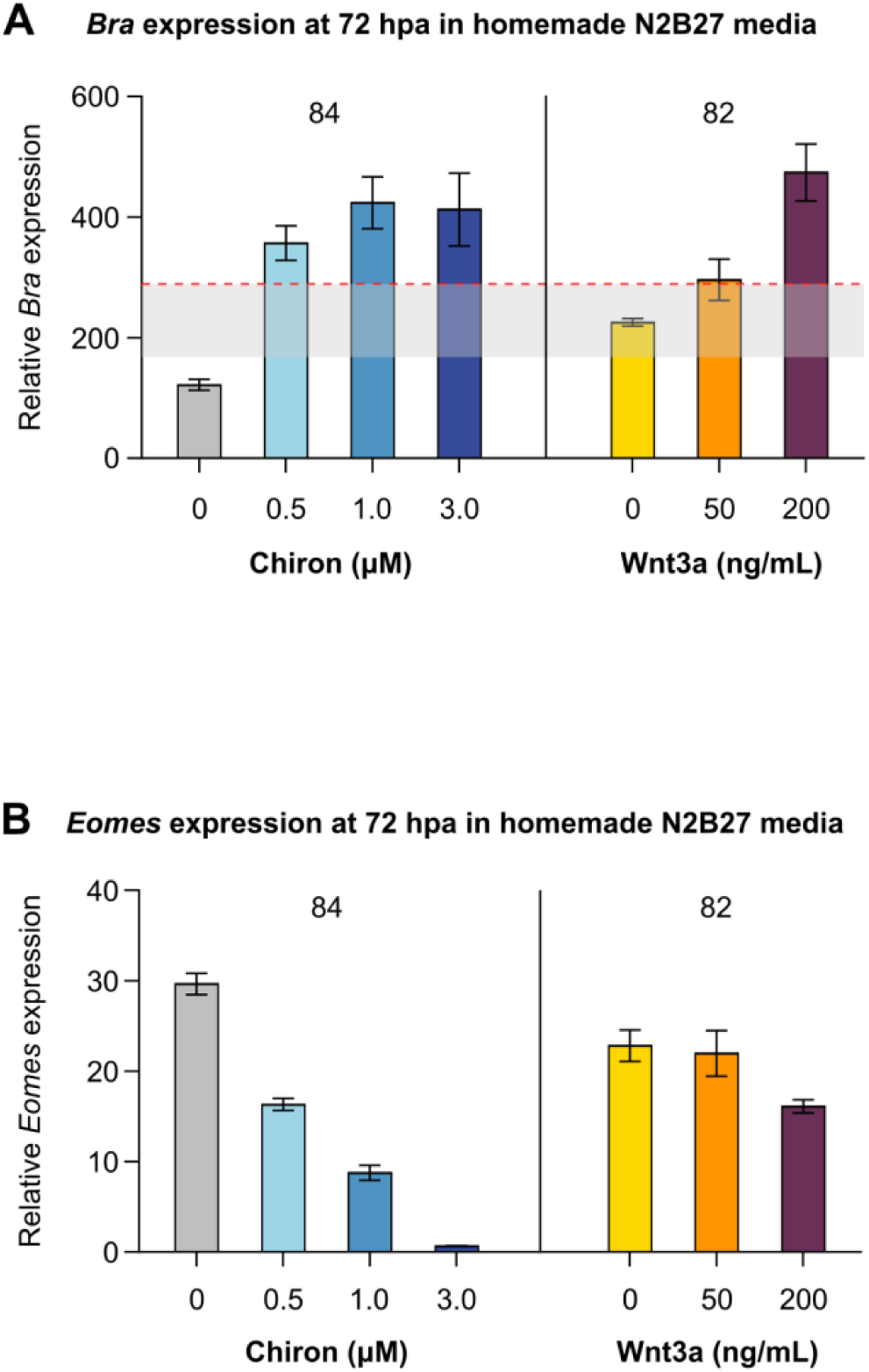
Comparison of *Bra* and *Eomes* mRNA expression levels in Chiron (Experiment 84)- versus Wnt3a (Experiment 82)-treated gastruloids in homemade N2B27 media. Aggregates were treated between 48 to 72 hpa with varying concentrations of Chiron or Wnt3a and the relative gene expression was analysed with RT-qPCR. Gene expression was normalized to the housekeeping gene *Atp5pb*. Relative (A) *Bra* and (B) *Eomes* expression levels were examined at 72 hpa. The numbers above the bar graphs signify the experiment number (Experiments 84 or 82). Bar graphs represent the mean ± SD.

**Figure 13.**
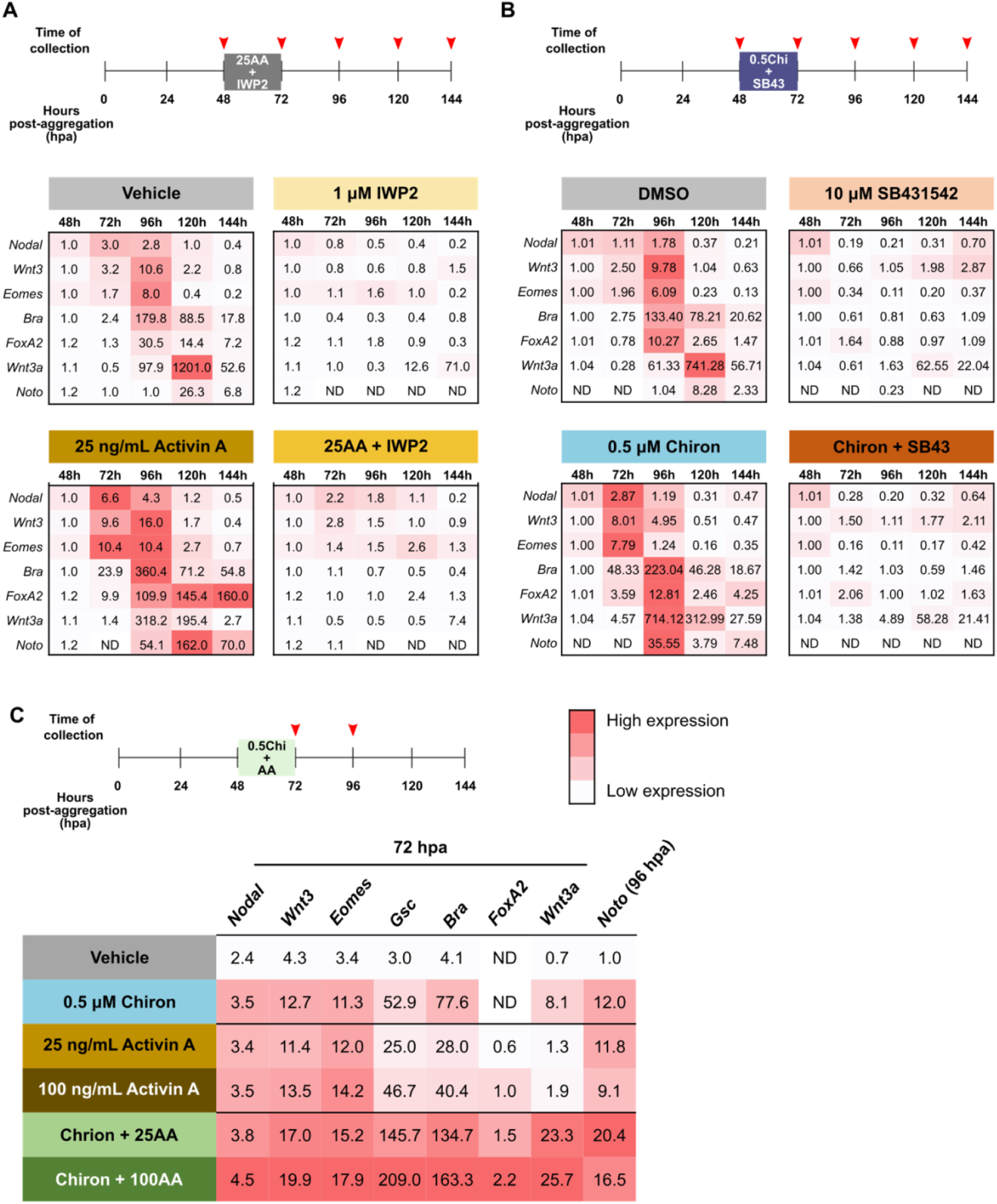
Cooperative and inter-dependent relationships between Wnt and Nodal signalling on gastrulation-, primitive streak-, late gastrulation-, and notochord-related genes in gastruloids. **(A)** Aggregates were treated with or without 25 ng/mL Activin A (25AA) and/or 1 μM IWP2 between 48 to 72 hpa. RNA was extracted every 24 hours between 48 to 144 hpa. Relative gene expression was quantified with RT-qPCR and heatmaps were generated for each condition to visualise the data. Gene expression was normalized to the housekeeping gene *Atp5pb* and relative to its expression at 48 hpa, or at the earliest time point at which reliable expression was detected. The values are the mean of three technical replicates from one independent experiment. ND = not detected. (Vehicle = HCl and DMSO). **(B)** Aggregates were treated with or without 0.5 μM Chiron and/or 10 μM SB431542 between 48 to 72 hpa. RNA was extracted every 24 hours between 48 to 144 hpa. Relative gene expression was quantified with RT-qPCR and heatmaps were generated for each condition to visualise the data. Gene expression was normalized to the housekeeping gene *Atp5pb* and was expressed relative to its expression at 48 hpa or at the earliest time point at which reliable expression was detected. The values are the mean of three technical replicates from one independent experiment. ND = not detected. **(C)** Aggregates were treated between 48 to 72 hpa with or without 0.5 μM Chiron and/or AA (25 or 100 ng/mL). Gene expression was analysed using RT-qPCR. Heatmap shows the relative gene expression at 72 hpa (or at 96 hpa for *Noto*). Gene expression was normalized to the housekeeping gene *Atp5pb*. The values are the average gene expression of three independent experiments. ND = not detected.

On the other hand, although *Bra* levels in 1.0 μM and 3.0 μM Chiron-treated gastruloids were comparable to *Bra* expression in 200 ng/mL Wnt3a-treated gastruloids (423.8 ± 42.9 and 412.7 ± 60.2 versus 474.1 ± 47.0), strong *Eomes* suppression was observed in 1.0 μM and 3.0 μM Chiron-treated gastruloids of Experiment 84 (8.8 ± 0.8 and 0.7 ± 0.0), compared to 200 ng/mL Wnt3a-treated gastruloids in Experiment 82 (16.1 ± 0.7) (Fig.12). Thus, the data suggest that, above-threshold, the levels of *Bra* induced by Wnt agonists do not directly correlate with the level of *Eomes* suppression.

Of note, in controls at 72 hpa, *Bra* expression of Experiment 82 was within the threshold range and 1.8-fold higher than that of Experiment 84, which was below-threshold (Fig.12A). In line with the expectation that *Eomes* levels would be higher at below-threshold *Bra* levels, *Eomes* expression was higher in the control of Experiment 84 versus Experiment 82 (Fig.12B).

### Absence of Wnt signalling inhibits *Eomes* gene expression in gastruloids

In the previous sections, we examined the effect of moderate or high Wnt signalling on *Eomes* expression. Here, we examined *Eomes* expression in the absence of Wnt signalling by treating the aggregates with the Wnt inhibitor IWP2 between 48 to 72 hpa (Fig.13A). As discussed previously, the control sequentially upregulated genes involved in gastrulation, primitive streak, and notochord and *Eomes* peaked at 96 hpa (Fig.13A). When Wnt signalling was inhibited, the sequential gene upregulation and *Eomes* expression were suppressed (Fig.13A). This shows that endogenous Wnt signalling is present between 48 to 72 hpa, and Wnt signalling is necessary for *Eomes* expression in gastruloids. Overall, our results reveal that *Eomes* expression exhibits a biphasic response to the level of Wnt signalling, with high levels of Wnt signalling suppressing, moderate levels promoting, and the lack of Wnt signalling suppressing *Eomes* expression.

### Wnt and Nodal signalling co-regulate gastrulation-related gene expression in gastruloids

Genes involved in gastrulation and mesoderm formation are co-regulated by Wnt and Nodal signalling. In our time course experiments, Chiron treatment induced earlier peak *Nodal* expression, and also altered *Eomes* and notochord-related gene expression (Fig.5B), which are downstream of Nodal signalling, suggesting that there is crosstalk between Wnt and Nodal signalling in gastruloids. To further investigate this interaction, and to determine if both pathways co-regulate gene expression in gastruloids, we performed Wnt and Nodal activation and inhibition time course RT-qPCR experiments.

#### Nodal activation and Wnt inhibition

To understand whether Nodal-mediated gene upregulation in gastruloids is affected by the absence of Wnt, Nodal was activated with 25 ng/mL Activin A (25AA) (Pauklin & Vallier, 2015; Schier & Shen, 2000; Whitman, 2001) while Wnt was inhibited with IWP2 between 48 to 72 hpa (Fig.13A). As discussed previously, there is a sequential gene upregulation in the control, and inhibiting Wnt abolishes all gene upregulation in the control, demonstrating that endogenous Wnt signalling is present between 48 to 72 hpa and is required for the sequential gene upregulation in controls. Activating Nodal signalling with 25AA leads to earlier and/or higher expression for most genes in gastruloids (Fig.13A). The Activin-dependent gene upregulation, however, was suppressed for all genes when Wnt was inhibited (Fig.13A). Moreover, blocking Wnt signalling suppressed *Nodal* and the Nodal target gene *Eomes*, both in the presence and absence of 25AA, which shows that Wnt may be regulating the Nodal pathway (Fig.13A).

#### Wnt activation and Nodal inhibition

We then examined the impact of inhibiting Nodal signalling on Wnt-mediated gene upregulation by treating the aggregates with the Nodal inhibitor SB431542 and 0.5 μM Chiron between 48 to 72 hpa (Fig.13B). Consistent with previous results, a sequential gene upregulation was observed in the control (Fig.13B). When Nodal was inhibited, all gene upregulation was suppressed in the control, which demonstrates that endogenous Nodal signalling is present between 48 to 72 hpa and is required for the temporal gene upregulation. As previously observed, treating gastruloids with Chiron led to earlier and/or higher gene expression compared to control (Fig.13B). The Chiron-mediated gene upregulation was suppressed for all genes when Nodal signalling was inhibited (Fig.13B). In addition, blocking Nodal signalling suppressed the expression of Wnt ligands *Wnt3* and *Wnt3a*, and the Wnt target gene *Bra*, both in the presence and absence of Chiron, which shows that Nodal may be regulating the Wnt pathway (Fig.13B).

#### Wnt and Nodal co-activation

Lastly, we investigated the effect of activating both pathways, by co-treating with 25 or 100 ng/mL Activin A and 0.5 μM Chiron (Fig.13C). The gene expression was examined at 72 hpa, at the time of gene upregulation, or at 96 hpa for *Noto*. Compared to control, Chiron or 25AA increased the expression of most genes (Fig.13C). The co-activation of Wnt and Nodal signalling further increased gene upregulation compared to Chiron or 25AA alone (Fig.13C). The same was observed for 100AA treatment. Gene expression was higher in Chiron- or 100AA-treated groups compared to control (Fig.13C). However, co-treatment further promoted gene upregulation compared to single-treatment (Fig.13C).

Overall, our data show that both Wnt and Nodal signalling are required between 48 to 72 hpa for the sequential gene upregulation in gastruloids. Moreover, inhibition of Nodal suppresses Wnt ligand and Wnt target gene expression, and inhibition of Wnt suppresses Nodal and Nodal target gene expression. Co-activation of both pathways further increases gene expression. These data suggest that there is a cooperative interaction between Wnt and Nodal signalling on gene upregulation in gastruloids, when Wnt is low or moderate.

## Discussion

### The effect of modulating Wnt signalling on notochord cell fate specification

Mouse gastruloids of the conventional protocol do not form notochord-like structures although a few node-like cells are present (Beccari et al., 2018; Turner et al., 2016; Van Den Brink et al., 2014). Here, we demonstrate for the first time that decreasing the dose of Chiron treatment (i.e., level of Wnt activation) used in the conventional protocol (i.e., 3.0 μΜ Chiron), promotes notochord-related gene expression and notochord-like structure formation in 120-hour mouse gastruloids. Moreover, our gene expression data show that modulating the dose of Chiron alters genes involved in biological processes that are regulated by the node and notochord in the embryo, such as dorso-ventral patterning, left-right patterning, neural tube patterning, and spinal cord development (Komatsu & Mishina, 2013; Tanabe & Jessell, 1996; L. Wilson & Maden, 2005). These results suggest that the notochord-like structures in gastruloids treated with lower Chiron concentration may be patterning the gastruloids. Overall, gastruloids treated with lower doses of Chiron may be a useful model to study notochord development and notochord-mediated patterning of the surrounding tissues.

In the embryo, the endoderm (*FoxA2+*/*Bra-*/*Sox17+*), notochord (*FoxA2+*/*Bra+*/*Noto+*), and tailbud progenitor cells (*FoxA2-*/*Bra+*) are organised in an anterior-to-posterior manner within the primitive streak (Ben Abdelkhalek et al., 2004; Burtscher & Lickert, 2009; Kanai-Azuma et al., 2002; Scheibner et al., 2021; Schifferl et al., 2023; Weinstein et al., 1994; Wilkinson et al., 1990; V. Wilson et al., 1995; Yamanaka et al., 2007). Consistent with embryonic studies showing that high levels of Wnt signalling lead to anterior truncation and posterior marker expansion (Petersen & Reddien, 2009), our gene expression data demonstrate that the dose of Chiron negatively correlates with anterior patterning genes and positively correlates with posterior patterning genes. Thus, vehicle-treated gastruloids may recapitulate a more anterior region or developmentally earlier stages of the embryo, compared to Chiron-treated gastruloids, and increasing doses of Chiron treatment may give rise to progressively more posterior regions or developmentally later stages of the embryo.

In most vehicle-, 0.5 μM-, and 1.0 μM Chiron-treated gastruloids, *FoxA2* mRNA is expressed ubiquitously. Since *FoxA2* expression is specific to the anterior primitive streak of mouse embryos (Sasaki & Hogan, 1993), it is likely that these gastruloids recapitulate the anterior primitive streak. Unlike *FoxA2*, *Bra* expression tends to be localized to one end in vehicle-, 0.5 μM-, and 1.0 μM Chiron-treated gastruloids. Thus, a *FoxA2*+/*Bra*+ double-positive domain and a *FoxA2*+/*Bra*- domain are present in gastruloids, which probably represent the axial mesoderm and definitive endoderm progenitors, respectively. The expression patterns of endoderm marker *Sox17*, notochord marker *Noto*, and *FoxA2* in 0.5 μM Chiron-treated gastruloids show that the *FoxA2*-expressing region is subdivided into a *Sox17*+ or *Noto*+ region, akin to the *FoxA2+/Bra+* and *FoxA2+/Bra-* subdivision, further supporting the presence of the axial mesoderm and definitive endoderm progenitors. Interestingly, although there is a clear division between *Bra*+ and *Bra*- regions or *Sox17*+ and *Noto*+ regions, the *FoxA2*+ domain is continuous in these gastruloids. This demonstrates that endoderm progenitor cells and nascent notochord-/node-like cells are located contiguous to each other in 0.5 and 1.0 μM Chiron-treated gastruloids. Of note, the *FoxA2*-/*Bra*+ tailbud-like region, which is detected in 3.0 μM Chiron-treated gastruloids, does not appear in vehicle-, 0.5 μM, and 1.0 μM Chiron-treated gastruloids.

In most 0.5 and 1.0 μM Chiron-treated gastruloids, *FoxA2*+/*Bra*+ and *FoxA2*+/*Bra*- tends to be expressed throughout the gastruloid. Interestingly, a third *FoxA2-*/*Bra-* domain is present in some 0.5 and 1.0 μM Chiron-treated gastruloids. In these gastruloids, the *FoxA2*+/*Bra*+ and *FoxA2*+/*Bra*- domains are organised into a continuous line-like structure, which spans the gastruloids from the mid-anterior to posterior ends. These gastruloids appeared to be more elongated than those that lack the *FoxA2-*/*Bra-* domain, suggesting that the appearance of the *FoxA2-/Bra-* domain is associated with the extent of elongation. In mouse embryos, the node cells not only contribute to the notochord, but also significantly colonize the floor plate, paraxial mesoderm, and primitive streak (Kinder et al., 2001). Thus, it is possible that the node-like cells in more elongated gastruloids are differentiating into non-notochordal cells, leading to the emergence of a *FoxA2-*/*Bra-* domain. The *FoxA2-*/*Bra-* domain may represent the paraxial mesoderm population, which downregulates both genes (R. S. Beddington et al., 1992; Sasaki & Hogan, 1993; Wilkinson et al., 1990; Yamanaka et al., 2007); however, additional investigations are required to confirm the identity of these cells. It will also be interesting to examine how the *FoxA2*+/*Bra*+, *FoxA2*+/*Bra*-, and *FoxA2-*/*Bra-* domains appear, segregate, and organise over time, using time lapse imaging of gastruloids generated with embryonic stem cells expressing Bra-GFP and FoxA2-RFP.

Gastruloids treated with 3.0 μM Chiron exhibit posterior *Bra* localisation (Beccari et al., 2018; Turner, Girgin, et al., 2017; Van Den Brink et al., 2014), reminiscent of *Bra* expression in the tailbud of the embryo (Herrmann, 1991; Turner, Girgin, et al., 2017; Wilkinson et al., 1990). A limited number of node-like cells are present in these gastruloids (Beccari et al., 2018; Turner, Alonso-Crisostomo, et al., 2017). Consistent with previous studies, we also observe posterior *Bra* localisation, which is mostly *FoxA2* negative, in 3.0 μM Chiron-treated gastruloids. Unlike gastruloids treated with vehicle or lower concentrations of Chiron, *FoxA2+* domains are difficult to detect in 3.0 μM Chiron-treated gastruloids and only a small patch of *FoxA2+*/*Bra*+ axial mesoderm-like cells is observed. Interestingly, the *FoxA2+*/*Bra*+ node-like cells are located in the mid-posterior region of the 3.0 μM Chiron-treated gastruloid, immediately anterior to the *FoxA2-*/*Bra+* posterior tailbud-like region, analogous to the location of the node cells in the tailbud of the mouse embryo (Ben Abdelkhalek et al., 2004; Schifferl et al., 2023; Ukita et al., 2009; Yamanaka et al., 2007). These data suggest that 3.0 μM Chiron-treated gastruloids recapitulate a more posterior region of the primitive streak, and are not conducive to the formation of anterior primitive streak-related structures, unlike 0.5 or 1.0 μM Chiron-treated gastruloids.

Regarding the HCR data, especially on vehicle-, 0.5 μM-, and 1.0 μM Chiron-treated gastruloids, the results should be interpreted with caution because they were obtained from one independent experiment with a small sample size. When the HCR experiment was repeated, very few notochord-like cells were found in the same experimental conditions. This is in part due to inter-lot media variability, which strongly affects mouse gastruloid formation and notochord-related gene expression. The media performance also tended to become sub-optimal with the passage of time. There was substantial variability in the results depending on the media conditions, even with the same lot of media. For instance, higher expression of notochord-related genes tended to be observed when the media was used within 3 months of the date of production; gastruloids set up with older media tended to express lower levels of notochord-related genes and exhibited impaired elongation in all treatment conditions. Of note, there was a significant interval between our HCR experiments as the subsequent experiment was set up after completing the HCR imaging of the previous experiment. Sub-optimal media performance drastically affected the HCR results: (1) gastruloids failed to elongate properly and (2) only a few notochord-like cells (*Noto*+ cells) emerged and failed to organise into line-like structures. One possible explanation may be that the media condition alters the endogenous signalling in gastruloids, such as Nodal and Wnt signalling, which drives notochord-related gene expression. The media effect was also observed in RT-qPCR and RNA-seq experiments, leading to a decrease in notochord-related gene expression across all conditions. Despite the media-dependent variability, the negative correlation between the dose of Chiron treatment and the level of notochord-related gene expression remained consistent in most of the RT-qPCR and RNA-seq experiments.

### Gastruloids upregulate gastrulation-, primitive streak-, and notochord-related markers in a sequential manner

Gastruloids of the conventional (Beccari et al., 2018; Stelloo et al., 2024; Suppinger et al., 2023; Turner, Girgin, et al., 2017) and cardiogenic (Rossi et al., 2021) protocols sequentially progress through embryonic developmental stages over time. In this vein, our time course RT-qPCR data also reveal that genes involved in gastrulation, primitive streak, and notochord are sequentially upregulated in gastruloids. Furthermore, the sequence of gene upregulation is akin to that observed in the embryo.

In vehicle-treated samples, most of the gastrulation and anterior primitive streak markers (*Nodal*, *Wnt3*, *Eomes*, *Gsc*, *FoxA2*, and *Bra*) (Ang et al., 1993; Arnold et al., 2009; Blum et al., 1992; Ciruna & Rossant, 1999; Conlon et al., 1994; Hancock et al., 1999; Herrmann, 1991; Kwon & Hadjantonakis, 2007; Liu et al., 1999; Russ et al., 2000; Sasaki & Hogan, 1993) reach peak gene expression levels at 96 hpa. *Chrd* mRNA, also a marker of the anterior primitive streak during the early stages of gastrulation (Klingensmith et al., 1999), is upregulated at 96 hpa although its expression does not peak until 120 hpa. Of note, *Cer1* mRNA, which is known to be present in the anterior primitive streak before the formation of the node in embryos (Biben et al., 1998), is not upregulated at the same time as other anterior primitive streak marker genes in gastruloids of our Chiron concentration experiments. Expression levels of *Wnt3a* and *Noto*, which are observed at the late-streak stage of the embryo when the node forms (Ben Abdelkhalek et al., 2004; Klingensmith et al., 1999; Takada et al., 1994), subsequently peak at 120 hpa. Genes that are expressed after the formation of the node (*Shh*, *Nog*, and *Cer1*) (Biben et al., 1998; Echelard et al., 1993; Klingensmith et al., 1999; McMahon et al., 1998), peak at 144 hpa. Thus, most of the gastrulation-, primitive streak-, and notochord-related genes are upregulated in vehicle-treated gastruloids in a sequential manner akin to that observed in the embryo. This temporal gene activation is likely to be mediated by endogenous Wnt3 and Nodal signalling, which are essential for the initiation of gastrulation in embryos (Conlon et al., 1994; Liu et al., 1999); we observe *Wnt3* and *Nodal* mRNA upregulation in vehicle-treated gastruloids and the loss of sequential gene upregulation when Wnt or Nodal signalling is inhibited. Low levels of endogenous Wnt and Nodal signalling have been reported to be present in gastruloids at 48 hpa (Turner, Girgin, et al., 2017). Since the β-catenin/Wnt signalling pathway activates a positive feedback loop by inducing the expression of *Wnt3* (Tortelote et al., 2013), the endogenous Wnt signalling present at 48 hpa may lead to a progressive increase in Wnt signalling over time in gastruloids. In line with this possibility, we observed a gradual upregulation of *Wnt3* and Wnt target gene *Bra* mRNA levels from 48 to 96 hpa in DMSO-treated gastruloids, which was abolished in the presence of the Wnt inhibitor IWP2 between 48 to 72 hpa.

Relative to control, treatment with Chiron tends to accelerate, by 24 hours, the peak expression of several genes involved in gastrulation, primitive streak, and notochord in gastruloids. The acceleration of peak gene expression is likely the result of earlier *Nodal* and *Wnt3* mRNA upregulation, which is observed at all doses of Chiron treatment. Wnt signalling induces *Wnt3* and *Nodal* gene expression in embryos (Liu et al., 1999; Tortelote et al., 2013), and 3.0 μM Chiron treatment has been shown to activate Wnt and Nodal signalling in gastruloids (Turner, Girgin, et al., 2017). Interestingly, the peak expression of *Gsc*, *FoxA2*, and *Bra* is accelerated only in 1.0 or 3.0 μM of Chiron-treated gastruloids. Since all three genes contain functional Wnt response elements in their promoters (Arnold et al., 2000; Villacorte et al., 2013; Watabe et al., 1995), it is possible that these genes require the presence of high levels of Wnt signalling. The acceleration of peak gene expression, however, does not radically alter the sequence of gene upregulation in 0.5 and 1.0 μM Chiron-treated gastruloids.

One of the most intriguing findings of our RT-qPCR time course experiments is that treatment with 3.0 μM Chiron suppresses *Eomes* and several notochord-related genes (*Chrd*, *Noto*, and *Shh*) at all time points in gastruloids. The suppression of *Eomes* and *Chrd* mRNA, which are expressed by the anterior mesoderm and anterior primitive streak in the embryo (Arnold et al., 2008, 2009; Ciruna & Rossant, 1999; Costello et al., 2011; Klingensmith et al., 1999), may seem to suggest that the anterior primitive streak-like cells are absent in 3.0 μM Chiron-treated gastruloids. However, we and others (Beccari et al., 2018) show that 3.0 μM Chiron-treated gastruloids upregulate *Gsc* and *FoxA2*, which are expressed specifically at the anterior primitive streak of embryos (Ang et al., 1993; Blum et al., 1992; Sasaki & Hogan, 1993). One possible explanation is that high Wnt signalling, induced by 3.0 μM Chiron, promotes the expression of some anterior primitive streak genes (e.g., *Gsc* and *FoxA2*) but suppresses others (e.g., *Chrd*).

Both *FoxA2* and *Bra*, highly expressed by the node and the notochord, are important for notochord development and maintenance, as well as for *Noto* expression in embryos (Ben Abdelkhalek et al., 2004; Weinstein et al., 1994; Wilkinson et al., 1990). In mouse embryonic stem cells, co-expression of *Bra* and *FoxA2* substantially increases the emergence of *Noto*-expressing cells (Schifferl et al., 2023). Our data, however, show that *Noto* expression is suppressed at all time points in 3.0 μM Chiron-treated gastruloids despite the concurrent upregulation of *Bra* and *FoxA2* at 72 hpa. In line with our results, Colombier and colleagues reported that while 90% of their 2D human induced pluripotent stem cells were *FoxA2* and *Bra* double-positive, most cells downregulated *FoxA2* and *Bra* soon after and failed to differentiate into *Noto*+ cells (Colombier et al., 2020). These findings suggest that *Bra* and *FoxA2* are not sufficient factors for notochord cell fate specification.

Our results indicate that *Eomes* may be important at the early stages of notochord development in gastruloids. Peak *Eomes* expression precedes that of *Noto* by 24 hours in vehicle-, 0.5 μM-, and 1.0 μM Chiron-treated gastruloids. *Eomes* expression is low in 3.0 μM Chiron-treated gastruloids, which have low levels of *Noto* mRNA. We also observe (1) strong positive correlations between the expression of *Eomes* and several notochord-related genes, namely, *Noto, Chrd* and *Shh* and (2) weak-to-moderate positive correlations, albeit not significant, between *Eomes* and other notochord-related genes, such as *Gsc*, *FoxA2*, *Cer1* and *Nog* in gastruloids.

In the gastrulating mouse embryo, *Eomes* expression occurs before *Noto* expression (Ben Abdelkhalek et al., 2004; Kwon & Hadjantonakis, 2007) and cells previously expressing *Eomes* are found in the notochord (Costello et al., 2011; Probst et al., 2017). *Eomes* mutant mouse embryos lack the anterior primitive streak population and the node (Russ et al., 2000), and *Eomes*-knockout mouse ESCs do not efficiently contribute to the notochord when injected into the inner cell mass of wildtype embryos (Arnold et al., 2008; Costello et al., 2011; Theeuwes et al., 2025). However, most studies examining *Eomes* focused mainly on the role of *Eomes* in non-notochordal cell types, such as the trophoblast, anterior visceral endoderm, definitive endoderm and cardiac mesoderm (Arnold et al., 2008; Costello et al., 2011; Nowotschin et al., 2013; Russ et al., 2000; Teo et al., 2011). As a result, the role of *Eomes* on notochord has been under-emphasized and this appears to have masked the connection between *Eomes* and notochord development, as there is little to no attention on *Eomes* expression in studies focusing on notochord formation. Our findings bring to light that *Eomes* expression may be a key factor at the early stages of notochord specification and suggest that more focus should be placed on *Eomes* in future studies examining notochord development.

It is also important to mention that although there is a lack of *Eomes* upregulation in 3.0 μM Chiron-treated gastruloids in our RT-qPCR data, a few *Eomes*+ cells can be found scattered within the gastruloid at 72 hpa by HCR imaging (Fig.S1). These *Eomes*+ cells may be the precursors to the *FoxA2+*/*Bra*+ node-like cells observed in 3.0 μM Chiron-treated gastruloids at 120 hpa. In this context, it will be interesting to further examine the expression of *Eomes* at the single-cell level in relation to the emergence of notochord/node-like cells.

One of the limitations of RT-qPCR analysis and bulk RNA sequencing is that individual variability, at the level of individual gastruloids within a treatment condition or subpopulation of cells within a single gastruloid, cannot be examined since multiple gastruloids are pooled to obtain enough RNA for analysis. It is therefore important to combine different experimental techniques to obtain a more comprehensive understanding of the changes in gene expression. Future studies will need to confirm that cells expressing *Eomes* are indeed the precursors to notochord- and node-like cells observed in gastruloids. Gastruloids generated with a transgenic mouse ESC line harbouring the Eomes-Cre/ROSA-LacZ constructs, which were previously used by Costello et al., to map cell fates in mouse embryos (Costello et al., 2011), will allow us to determine whether the notochord-like cells have previously expressed *Eomes*. It will also be necessary to examine if the absence of *Eomes* impairs the emergence of notochord-like cells in gastruloids, using *Eomes*-null mouse ESCs.

### The cooperative and antagonistic relationship between Wnt and Nodal signalling in gastruloids and the Wnt Goldilocks effect on *Eomes* expression

#### Interaction between Wnt and Nodal signalling

Nodal signalling is another major pathway involved in several embryonic developmental processes, including gastrulation (Brennan et al., 2001; Conlon et al., 1994) and notochord formation (Conlon et al., 1994; Dunn et al., 2004; Thisse et al., 2000; Vincent et al., 2003). Nodal signalling also induces the expression of *Eomes* (Brennan et al., 2001; Nowotschin et al., 2013; Simon et al., 2017), which plays an important role in gastrulation and anterior primitive streak specification in mouse embryos (Russ et al., 2000; Theeuwes et al., 2025). Given that *Eomes* and notochord formation are downstream of Nodal signalling, our data which demonstrate that the level of *Bra* (i.e., Wnt signalling) at 72 hpa modulates *Eomes* and several notochord-related gene expression, indicate that there is crosstalk between Wnt and Nodal signalling in gastruloids.

Mouse embryos lacking *Wnt3* do not express *Nodal* mRNA (Liu et al., 1999), while *Nodal*-null mouse embryos do not express *Wnt3* mRNA (Brennan et al., 2001), showing that Wnt and Nodal signalling regulate each other’s ligand expression. As expected, the proximal epiblast enhancer of the *Nodal* promoter contains two TCF/β-catenin binding sites (Ben-Haim et al., 2006) and *Nodal* expression is activated by Wnt signalling (Ben-Haim et al., 2006; Gadue et al., 2006; Turner, Girgin, et al., 2017). Similarly, binding sites of the Nodal downstream effector Smad2/3 are found in the *Wnt3* promoter and activating Nodal signalling induces higher *Wnt3* mRNA expression (Estarás et al., 2017; Gadue et al., 2006).

The loss of either Wnt3 or Nodal compromises gastrulation, primitive streak formation, and mesendoderm gene expression in mouse embryos (Brennan et al., 2001; Conlon et al., 1994; Liu et al., 1999). Several mesendoderm genes contain both Nodal signalling effector Smad2/3 and Wnt signalling effector TCF/β-catenin binding sites in their promoters, indicating that Wnt and Nodal signalling co-regulate these genes (Reid et al., 2012; Wang et al., 2017). Interestingly, inhibition of Wnt suppresses the binding of Smad2/3, while inhibition of Nodal signalling suppresses the binding of TCF3 to the upstream regulatory regions of mesendoderm genes (Funa et al., 2015; Wang et al., 2017). In contrast, activation of both Wnt and Nodal signalling, as compared to activation of Wnt or Nodal signalling alone, leads to higher occupancy of Wnt and Nodal effectors to the promoters and higher expression of several mesendoderm genes (Estarás et al., 2017; Reid et al., 2012).

In addition to the cooperative interaction, a reciprocal antagonistic interaction has also been described between Wnt and Nodal signalling. The Nodal/Smad/Eomes anterior module inhibits the Bra/Wnt3a posterior module, by suppressing Bra binding to the chromatin and decreasing chromatin accessibility of Bra-regulated genes (Schüle et al., 2023; Wehmeyer et al., 2025). In the context of anterior visceral endoderm (AVE) differentiation, activating β-catenin/Wnt signalling abolished AA-mediated AVE differentiation, while inhibiting Wnt signalling enhanced AA-mediated AVE differentiation (Schumacher et al., 2024). Thus, Nodal signalling inhibits Wnt-mediated cell differentiation and vice versa depending on the context.

Consistent with the literature, our study establishes that there is a reciprocal, interdependent and cooperative interaction between Wnt and Nodal signalling in mouse gastruloids: Wnt or Nodal signalling activation induces earlier and/or higher expression of gastrulation-, primitive streak-, and notochord-related genes in gastruloids; activation of Wnt signalling induces earlier expression of *Nodal* and Nodal target gene *Eomes* expression while activation of Nodal signalling induces Wnt ligands and Wnt target gene *Bra* expression in mouse gastruloids; Wnt signalling inhibition suppresses *Nodal* expression and Nodal signalling inhibition downregulates *Wnt3* expression in gastruloids. Thus, suppression of gastrulation-, primitive streak-, and notochord-related genes occurs in the presence of Wnt or Nodal inhibitors in gastruloids. Surprisingly, inhibition of Wnt signalling suppresses Nodal-mediated gene upregulation and vice versa, suggesting that Wnt and Nodal signalling are both necessary and act in concert to regulate the expression of genes involved in gastrulation and mesendoderm in gastruloids. In this vein, co-activation of Wnt and Nodal signalling, relative to Wnt only or Nodal only activation, enhances or synergistically increases genes involved in gastrulation, primitive streak, and notochord in gastruloids.

On the other hand, we also demonstrate that high Wnt signalling as signified by high *Bra* levels in 3.0 μM Chiron-treated gastruloids suppresses *Eomes* and notochord-related gene upregulation as well as the emergence of notochord-like cells. Across experiments with different treatments and media types, gastruloids with high levels of *Bra* (i.e., high Wnt signalling) suppress *Eomes* expression. Thus, our study suggests that both cooperative and antagonistic interactions between Wnt and Nodal signalling is present in gastruloids, and the type of interaction depends on the level of Wnt signalling.

#### The Wnt Goldilocks effect on *Eomes* mRNA expression

Using *Bra* expression as a readout of Wnt signalling, we demonstrate that *Eomes* expression exhibits a biphasic response to the level of Wnt signalling between 48 to 72 hpa in mouse gastruloids. In the absence of Wnt signalling, *Eomes* expression is suppressed. At low levels of *Bra*, *Eomes* expression is low. *Eomes* expression is promoted in the presence of moderate, within-threshold *Bra* levels, while *Eomes* expression is suppressed at above-threshold *Bra* levels in gastruloids. Together, our data suggest that there may be a Wnt Goldilocks effect on *Eomes* expression in gastruloids, i.e., optimal *Eomes* expression occurs when Wnt signalling is at an intermediate level — not too low and not too high.

#### The *Eomes*-inhibitory *Bra* threshold range

Wymeersch and colleagues demonstrated that different regions of the tailbud exhibit varying levels of Bra protein in mouse embryos and the tailbud regions expressing higher levels of Bra tended to adopt a mesodermal fate over a neural cell fate (Wymeersch et al., 2016). A recent study by Binagui-Casas et al., identified a Bra protein threshold value in the Sox2/Bra-double positive neuromesodermal progenitor cell population *in vitro*, above which cells were biased towards a mesodermal fate and below which cells exhibited a higher propensity towards neuroectodermal differentiation (Binagui-Casas et al., 2025).

Here, we identify a potential threshold range of *Bra* gene expression (i.e., Wnt signalling) in gastruloids, above which *Eomes* is suppressed rather than induced by Wnt signalling, via the direct comparison of *Eomes* and *Bra* expression levels. This *Eomes*-inhibitory threshold range is apparent in both Chiron and Wnt3a concentration experiments. Our findings may have important implications for studies examining cell fate decisions requiring *Eomes* expression, such as cardiac mesoderm and endoderm fates (Arnold et al., 2008; Costello et al., 2011). If *Eomes* is a pre-requisite for notochord formation, the presence of an *Eomes*-inhibitory *Bra* threshold will also influence notochord cell fate decisions; this offers an explanation as to why notochord-like cells are few or absent in 3.0 μM Chiron-treated gastruloids.

Further investigation is needed to discern the underlying mechanisms behind the high Wnt signalling-mediated suppression of *Eomes* mRNA. One possibility may be that above-threshold Wnt signalling suppresses *Nodal* mRNA expression, thereby inhibiting Nodal pathway activation. However, this does not seem plausible as Nodal protein expression and Nodal reporter activity are detected in 3.0 μM Chiron-treated gastruloids at 72 hpa (Turner, Girgin, et al., 2017). Moreover, inhibition of Nodal signalling with SB43 between 48 to 72 hpa severely reduced Bra protein levels, suggesting that endogenous Nodal signalling was present in 3.0 μM Chiron-treated gastruloids (Turner, Girgin, et al., 2017). In line with these observations, our data show that *Nodal* mRNA expression is upregulated in response to 3.0 μM Chiron and the level of *Nodal* expression does not always correlate with *Eomes* expression. In most cases, *Nodal* expression in samples expressing above-threshold *Bra* levels (e.g., 3.0 μM Chiron-treated groups) was similar to or slightly lower than those observed in below-threshold samples (data not shown).

Alternatively, high Wnt signalling may alter the transcriptional regulatory landscape. In response to Wnt signalling activation, β-catenin accumulates in the cytoplasm and nucleus, and binds to transcription factors to activate or repress Wnt target genes. Studies have shown that β-catenin has many binding partners (Valenta et al., 2012). If there are transcription factors or genes that negatively regulate *Eomes*, which bind to β-catenin with low-affinity, the presence of excessive β-catenin, as a result of high Wnt signalling, may promote β-catenin’s interaction with these transcription factors or gene promoters, leading to *Eomes* suppression. Another potential explanation is that increased β-catenin binding to its partners decreases the pool of free, non-β-catenin-bound transcription factors. This may lead to *Eomes* suppression, if the transcription factors positively regulate *Eomes* expression through β-catenin-independent mechanisms. As β-catenin interacts with Brg-1, a component of the SWI/SNF chromatin remodelling complex (Barker, 2001), there is also a possibility that gene expression is altered as a result of chromatin remodelling.

Bra, the downstream target of Wnt signalling (Arnold et al., 2000; Liu et al., 1999; Yamaguchi et al., 1999), is a nuclear transcription factor that also regulates chromatin remodelling of several genes (Beisaw et al., 2018). Based on our observation that the level of *Bra* expression does not positively correlate with the level of *Eomes* suppression at above-threshold *Bra* levels, immediate *Eomes* gene suppression is likely to be mediated through *Bra*-independent mechanisms. Nonetheless, there remains a possibility that Bra-mediated chromatin remodelling plays a role in *Eomes* suppression at later time points. In this context, more investigation is required to determine the underlying mechanisms behind Wnt/β-catenin-mediated *Eomes* suppression.

At first glance, our findings that high *Bra* expression (i.e., high Wnt signalling) negatively impacts notochord formation may appear to be inconsistent with the literature which indicates that high Bra expression or Wnt signalling is important for notochord development. However, upon closer examination, the literature shows that high *Bra* expression and Wnt signalling are important for the development of the posterior notochord. The loss of one *Bra* allele (heterozygous mutant) in mice leads to impaired posterior notochord formation (Chesley, 1935). The anterior notochord develops normally in *Bra* heterozygous mutants, suggesting haplosufficiency of *Bra* in notochord specification and anterior notochord formation (Chesley, 1935). Reducing Wnt signalling at the notochord via notochord-specific genetic ablation of β-catenin leads to posterior notochord truncation in mouse embryos (Ukita et al., 2009). It should be noted, however, that Ukita and colleagues used a transgenic Cre recombinase system, which was active from E8.25 onwards, to knock out β-catenin (Ukita et al., 2009). Since the anterior primitive streak is specified at the early stages of gastrulation (Kinder et al., 2001), and the node and notochord appear from E7.5 (Ben Abdelkhalek et al., 2004), the Cre system will have reduced Wnt signalling after notochord specification and the early stages of notochord development. Thus, it is possible that moderate levels of Wnt signalling are sufficient for the initial stages of notochord cell specification and the development of the anterior notochord. Our results presented in this paper, therefore, do not diverge from the literature and they may be providing new insights into the requirements of notochord cell fate specification, particularly with regard to Wnt signalling, in gastruloids.

### The differences between Chiron and Wnt3a treatment on notochord-related gene expression in gastruloids

#### Notochord-related genes are expressed in Wnt3a-treated gastruloids

Gastruloids treated with 100 ng/mL Wnt3a exhibit elongation and posterior *Bra* localisation, similar to 3.0 μM Chiron-treated gastruloids (Turner, Girgin, et al., 2017). Consistent with this finding, our data also show that treatments with 50, 100, and 200 ng/mL Wnt3a induce elongation in gastruloids. Our RNA-seq data, however, indicate that the transcriptomic profiles of Wnt3a-treated gastruloids are more similar to those of 0.5 and 1.0 μM Chiron-treated gastruloids, as compared to 3.0 μM Chiron-treated gastruloids. This is further supported by the spatial distribution of *FoxA2* and *Bra* in Wnt3a-treated gastruloids observed with HCR, which is akin to 0.5 and 1.0 μM Chiron-treated gastruloids. Wnt3a-treated gastruloids contain *FoxA2+*/*Bra*+ and *FoxA2+*/*Bra*- domains, most likely representing the axial mesoderm-like and endoderm-like cells, respectively, which form a continuous, line-like structure. On the other hand, Wnt3a-treated gastruloids lacked *FoxA2*-/*Bra*+ tailbud-like domains, which were present in 3.0 μM Chiron-treated gastruloids. Thus, Wnt3a-treated gastruloids appear to form notochord-like structures, similar to 0.5 and 1.0 μM Chiron-treated gastruloids. Although there is an increasing trend in notochord-related gene expression in Wnt3a-treated gastruloids, compared to BSA control, most genes do not reach significance in RT-qPCR or RNA-seq analysis. This lack of significance is presumably due to high batch-to-batch variability stemming from the media effects, which affected the Wnt3a experiments substantially more than Chiron experiments (data not shown).

#### Wnt3a treatment, compared to Chiron, appears to induce weaker *Eomes* gene suppression in experiments performed with homemade media

In experiments performed with homemade media, treatment with Wnt agonists led to *Bra* gene expression above the *Eomes*-inhibitory threshold levels. Interestingly, a direct comparison between the Chiron and Wnt3a concentration experiments with homemade media (Experiments 84 and 82) suggests that Wnt3a-mediated *Eomes* suppression may be weaker than that of Chiron. *Bra* expression in 200 ng/mL Wnt3a-treated gastruloids of Experiment 82 was comparable to or higher than those in 0.5, 1.0, and 3.0 μM Chiron-treated gastruloids of Experiment 84. Yet, treatment with 200 ng/mL Wnt3a only moderately suppressed *Eomes*, to levels equivalent to that of 0.5 μM Chiron-treated gastruloids. Overall, these results indicate that (1) Wnt3a-mediated *Eomes* suppression is less robust than that of Chiron and (2) above the *Eomes*-inhibitory threshold, the level of *Bra* expression does not positively correlate with the level of *Eomes* suppression.

Although both Chiron and Wnt3a activate the β-catenin/Wnt signalling pathway, there are several fundamental differences between Chiron and Wnt3a, which may account for weaker *Eomes* suppression by Wnt3a than by Chiron. Wnt signalling induces the expression of its own negative regulators, such as Axin2 and DKK1 (González-Sancho et al., 2005; Jho et al., 2002). Whereas Wnt3a-mediated Wnt signalling is modulated by the presence of these negative regulators, Wnt signalling by Chiron, a pharmacological inhibitor of GSK3 (Ring et al., 2003), is less likely to be affected by the endogenous negative feedback regulations of Wnt signalling. In addition, treatment with Chiron leads to sustained nuclear β-catenin localisation; this is in contrast to the transient Wnt3a-induced nuclear β-catenin localisation, which declines after 5 hours of treatment (Massey et al., 2019). The excessive and constant presence of β-catenin in the nucleus may promote or discourage the assembly of certain transcription factor complexes, thereby biasing the accessibility of the DNA and altering the gene expression landscape.

As mentioned above, the comparison between the Chiron versus Wnt3a experiments with homemade media showed that *Bra* expression above the *Eomes*-inhibitory threshold did not correlate with the level of *Eomes* suppression. This lack of correlation was also observed within the Chiron concentration experiment performed with homemade media (Experiment 84), in which a Chiron dose-dependent *Eomes* suppression occurred but no substantial differences in *Bra* expression levels were observed among 0.5, 1.0, and 3.0 μM Chiron-treated gastruloids. One possible explanation may be that *Bra* expression reaches a plateau at high levels of expression. Indeed, the levels of Chiron-induced *Bra* expression in Experiment 84 did not diverge markedly from those induced by 3.0 μM Chiron in Experiments 70, 72, and 73, performed with commercial media. On the other hand, it has been reported that the level of nuclear localisation of β-catenin positively correlates with the dose of Chiron or Wnt3a (Massey et al., 2019). If the presence of excessive nuclear β-catenin results in the suppression of *Eomes*, the Chiron or Wnt3a concentration-dependent increase in nuclear β-catenin localisation may induce a dose-dependent *Eomes* suppression. In this case, whether β-catenin nuclear localisation is transient or sustained, as discussed above, will also affect the level of *Eomes* suppression. This may account for the stronger suppression of *Eomes* observed with Chiron compared to Wnt3a treatment.

### Media-dependent variability can cause substantial alterations in gene expression profiles in gastruloids

Our results indicate that inter- and intra-lot variability of commercial media significantly affect the morphology and gene expression profiles of gastruloids, leading to differences in the levels of *Eomes* and *Bra* mRNA in vehicle-treated gastruloids and in the Wnt agonist-induced gene upregulation. Moreover, the use of homemade media, instead of commercial media, has profound impacts on the results in both Chiron- and Wnt3a-concentration experiments. Substantially higher levels of endogenous *Bra* and *Eomes* mRNA at 72 hpa were detected in vehicle-treated gastruloids with homemade media versus those with commercial media. Furthermore, peak *Eomes* expression occurred 24 hours earlier, at 72 hpa, in vehicle-treated gastruloids cultured in homemade media, relative to those in commercial media. These results may be indicative of the presence of higher endogenous Wnt and Nodal signalling, leading to earlier activation of *Eomes* in vehicle-treated gastruloids in homemade media versus in commercial media.

If high endogenous Wnt signalling is present in gastruloids cultured in homemade media, this will alter the Wnt agonist-mediated responses, as a small increase in Wnt signalling by Chiron or Wnt3a can bring the *Bra* levels above the *Eomes*-inhibitory threshold and trigger *Eomes* suppression. Consistent with this possibility, the concentrations of Chiron or Wnt3a that induced below-threshold *Bra* levels and promoted *Eomes* expression in commercial media experiments (e.g., 0.5 and 1.0 μM Chiron; 200 ng/mL Wnt3a), induced above-threshold *Bra* levels and triggered *Eomes* suppression in homemade media experiments. Of note, in the Chiron concentration experiments, *Eomes* mRNA levels in the 0.5 and 1.0 μM Chiron-treated groups in homemade media were substantially higher, even after the suppression, than those observed in commercial media experiments when *Eomes* was promoted. This is possibly due to the high endogenous Nodal signalling in gastruloids cultured in homemade media, leading to high baseline levels of *Eomes* mRNA. Overall, these results highlight the importance of characterising the media prior to and in between experiments, and using the same media throughout the experiments in order to obtain reproducible results.

## Conclusion

We explored the relationship between genes and signalling pathways important for notochord development using gastruloids, with a special focus on Wnt signalling. We were able to discover that the level of Wnt signalling at the early stages of gastruloid formation modulates *Eomes* and notochord-related gene expression, which are downstream of Nodal signalling. Our results indicate that the interaction between Wnt and Nodal signalling can be both cooperative and antagonistic in mouse gastruloids, and that the level of Wnt signalling can be a defining factor in determining the type of interaction. We demonstrate that moderate levels of Wnt signalling may be important at the early stages of notochord cell fate specification, bringing to light the importance of optimizing the level of Wnt activation to develop more efficient *in vitro* notochord protocols. Moving forward, it will be intriguing to further investigate if this kind of delicate interaction between signalling pathways, as identified in our study in the context of notochord formation in gastruloids, is also present in the embryo and affects other cell fate specifications. Overall, our study establishes mouse gastruloids as a promising *in vitro* ESC model for mouse notochord development.

## Materials and Methods

### Routine cell culture

E14TG2a (E14) cells were a gift from Dr. Anna Bigas (IMIM, Barcelona, Spain). Cells were seeded on 0.1% gelatin (Sigma, G1890)-coated plates and cultured in ES LIF media. ES LIF media consisted of Glasgow’s Minimum Essential Media (GMEM; Gibco, 21710025) supplemented with 1X sodium pyruvate (Gibco, 11360-039), 1X non-essential amino acids (NEAA; Gibco, 11140-035), 1X GlutaMax (Gibco, 35050-061), 0.1 mM 2-mercaptoethanol (Life Technologies S.A, 31350010), 10% or 15% foetal bovine serum (FBS; Gibco, 10270-106), and 10 ng/mL recombinant murine leukaemia inhibitory factor (LIF; Qkine, Qk018). Cells were maintained at 37°C in a humidified incubator with 5% CO_2_. Media was replaced daily and cells were passaged every two days.

### Gastruloid formation assay

Gastruloid formation assays were performed with commercial or homemade N2B27 media. Commercial N2B27 media, also known as NDiff® 227, were obtained from Takara Bio (catalogue #Y40002, or #XA0530). Homemade N2B27 was prepared by modifying the recipe published by (Mulas et al., 2019). Equal amounts of (1) Dulbecco’s Modified Eagle Medium:Nutrient Mixture F-12 (DMEM/F12, Gibco, 21331-020) supplemented with 1X N2 (Gibco, 17502-048) and (2) Neurobasal media (Gibco, 21103-049) supplemented with 1X B27 (Gibco, 17504-044) were mixed to make the complete medium, containing a final concentration of 0.5X N2 and 0.5X B27. A final concentration of 50 μM 2-mercaptoethanol and 2 mM L-Glutamine (Gibco, 25030-024) was added to the complete medium.

For the gastruloid formation assay, three hundred cells in 40 μL of N2B27 media were seeded per well in non-adherent U-bottomed 96-well plates (Grenier Bio-one, 650185) or CELLSTAR® Cell-repellent U-bottom 96-well plates (Grenier Bio-one, 650970). Cells were maintained at 37°C in a humidified incubator with 5% CO2 until they were collected for downstream analyses. Aggregates were treated for 24 hours at 48 hours post-aggregation (hpa) by adding 150 μL per well of N2B27, containing the following treatments: DMSO (Sigma, D2438), Chi99021 (Chiron or Chi; Sigma, SML1046-5MG), BSA (ThermoFisher, AM2616), Wnt3a (Peprotech, 315-20), HCl (Sigma, H9892), Activin A (AA; Qkine, QK005), SB431542 (SB43; Tocris, 1614), or Inhibitor of Wnt Production-2 (IWP2; Sigma, I0536). DMSO was used as the vehicle for Chi, SB43, and IWP2 treatments. BSA was the vehicle for Wnt3a treatments. HCl was the vehicle for AA treatments. From 72 hpa onwards, 150 μL of the medium in the well was replaced with fresh N2B27 every 24 hours. Brightfield pictures of aggregates were taken with the EP50 digital camera (Olympus), which was connected to the CKX53 inverted microscope (Olympus).

The following concentrations were used for each experiment:

Chiron concentration experiments: 0 (DMSO), 0.5, 1.0, 3.0 μM Chiron

Wnt3a concentration experiments: 0 (BSA), 10, 40, 50, 100, 200 ng/mL Wnt3a SB43 experiments: control (DMSO), 10 μM SB43, 0.5 μM Chiron, 10 μM SB43 + 0.5 μM Chiron

IWP2 experiments: control (DMSO + HCl), 1 μM IWP2, 25 ng/mL Activin A, 1 μM IWP2 + 25 ng/mL Activin A

Activin Chiron experiments: control (DMSO + HCl), 25 ng/mL Activin A, 100 ng/mL Activin A, 0.5 μM Chiron, 25 Activin A + 0.5 μM Chiron, 100 Activin A + 0.5 μM Chiron

### Ribonucleic acid (RNA) isolation and reverse-transcriptase quantitative polymerase chain reaction (RT-qPCR) analysis

Gastruloids, treated with various treatments between 48 to 72 hpa, were collected at 120 hpa or every 24 hours between 48 to 144 hpa for time course experiments. Total cellular RNA was extracted from gastruloids and treated with DNase I, using the RNeasy Micro Kit (Qiagen, 74004). For RT-qPCR analysis, RNA was quantitated using the NanoDrop One spectrophotometer (Thermo Scientific). RNA was then reverse transcribed into cDNA with random hexamers and Superscript IV reverse transcriptase (SSIV; Invitrogen, 18091050) using the Mastercycler® nexus -PCR Thermal Cycler (Eppendorf). Real-time PCR was performed using SYBR Green (Roche, 04707516001). Mouse gene-specific primers for *Hmbs, Nodal, Wnt3, Eomes, Bra, Wnt3a, Noto, Shh, Nog*, and *Cer1* were purchased from OriGene Technologies, Inc. For *Atp5pb* mRNA expression, forward primer: CAACAAGGGCCTTTCACACA and reverse primer: CCAAGCACATAAGGTCCTGTTACA were used. For *Gsc* mRNA expression, forward primer: TTCGGGAGGAGAAGGTGGAGGTCT and reverse primer: ACGTCTTGTTCCACTTCTCGGCGT were used. For *Chrd* mRNA expression, forward primer: TGCTGTCCCGTGTGTCCAGAGAA and reverse primer: CCTCCAGCTCCGGTCACCATCAAA were used. For *FoxA2* mRNA expression, the forward primer (purchased from OriGene Technologies, Inc.) and reverse primer: GCCTTGAGGTCCATTTTGTGG were used. Samples were loaded in a white LightCycler 480 Multiwell Plate 384 (Roche, 04729749001) and sealed with a MicroAmp™ Optical Adhesive Film (ThermoFisher, 4311971) or a LightCycler® 480 Sealing Foil (Roche, 04729757001). The LightCycler® 480 Real-Time PCR System (Roche) was used to detect the level of gene expression. Levels of mRNA were normalized to housekeeping gene *Hmbs* and *Atp5pb* expression or *Atp5pb* expression. Primer efficiencies were calculated using the web-based Chainy software (Mallona et al., 2017) and relative gene expression was calculated using a method described by Vandesompele and colleagues (Hellemans et al., 2007; Vandesompele et al., 2002).

### RNA sequencing

For RNA sequencing analysis, gastruloids were treated with varying concentrations of Chiron or Wnt3a between 48 to 72 hpa and collected at 120 hpa. Total cellular RNA was extracted from gastruloids and treated with DNase I, using the RNeasy Micro Kit (Qiagen, 74004). The quality and quantity of the isolated RNA was assessed using the TapeStation system (Agilent Technologies). Library preparation was performed on 1 μg of total RNA and sequenced using the NovaSeq 6000 system, S1, 2x100 bp (Illumina). Sequencing was performed by the Centro Nacional de Análisis Genómico institute (CNAG, Barcelona, Spain).

### Bulk RNA-seq bioinformatic analysis

#### I. Experimental design and data set

Bulk RNA sequencing was performed on nine culture conditions, each collected in three independent experimental batches (batches 56, 59 and 65), for a total of 27 libraries. The conditions comprised three controls — basal medium (N2B27), the vehicle control for the CHIR arm (DMSO) and the vehicle control for the WNT arm (BSA) — and two dose–response arms: a CHIR99021 arm at 0.5, 1 and 3 µM (Chi0.5, Chi1, Chi3) and a WNT arm at 50, 100 and 200 ng/mL (W50, W100, W200). Each condition was represented once per batch, giving a fully crossed condition × batch design with n = 3 biological replicates per condition.

Reads were aligned and summarised to a gene-level count matrix of 35,816 annotated *Mus musculus* genes × 27 samples. All downstream analyses started from this raw, unnormalised integer count matrix.

#### II. Quality control

Library quality was assessed from two per-sample summary statistics computed directly on the raw count matrix: the total number of assigned reads (library size) and the number of genes with at least one assigned read (detected-gene count). Samples were plotted in this two-dimensional QC space and annotated by condition, batch, protocol arm and treatment status, so that technical outliers could be distinguished from condition-driven variation.

Library sizes ranged from 26.5 to 53.5 million assigned reads (median 41.4 million) and detected-gene counts from 22,536 to 25,243 (median 24,456). Sequencing depth and transcriptome complexity were therefore comparable across the panel, and no library was excluded on QC grounds.

One sample (DMSO, batch 56) was the lowest on both metrics and was flagged as a potential outlier; because it remained within a reasonable range and its removal did not change the feature-selection outcome, it was retained in all analyses.

#### III. Normalisation

For the exploratory (unsupervised) analyses, counts were normalised to a common library size. Each sample’s counts were divided by its own library size and rescaled to the median library size across the panel; the median rather than the mean was used as the target depth because it is robust to the low-depth sample identified during QC. Size-factor-normalised counts were then variance-stabilised by a log1p transform, x ↦ log(1 + x).

Differential expression analysis (Section VI) was performed on the raw integer counts, using the median-of-ratios size factors estimated internally by DESeq2; the normalisation described in this paragraph was not applied to that analysis.

#### IV. Feature selection

Highly variable genes were selected in a condition-agnostic manner, i.e. without reference to the experimental labels, so that the selection could not bias the downstream condition comparisons.

The mean and standard deviation of log1p-normalised expression were computed for every gene. Because the standard deviation of RNA-seq data is strongly mean-dependent, this trend was removed before ranking: genes were binned along the mean-expression axis (200 genes per bin), the modal standard deviation of each bin was taken as the expected technical dispersion at that expression level, and a cubic B-spline with 10 interior knots placed at equally spaced quantiles of the mean was fitted through these bin summaries. The residual, defined as the observed standard deviation minus the fitted trend, was used as the variability score. The mode was preferred over the mean or median as the bin summary because it tracks the bulk of non-variable genes and is insensitive to the small number of genuinely variable genes within each bin.

Genes with a detrended standard deviation above 0.2 were retained as highly variable and used for principal-component analysis. The detrended profile and the resulting gene set were verified to be insensitive to inclusion of the QC-flagged sample.

#### V. Dimensionality reduction and batch-effect assessment

Principal-component analysis (PCA) was applied to the log1p-normalised expression matrix restricted to highly variable genes, without additional scaling of genes. Samples were visualised in all pairwise projections of the first five components and coloured by condition, protocol arm, treatment status and batch. The proportion of variance explained by each component was inspected to determine the number of informative components; the leading three components were retained. Component interpretation was supported by loading plots showing, for each pair of components, the 100 genes with the largest mean squared loading.

This first PCA showed that the dominant axes of variation separated samples by experimental batch rather than by condition. To recover the condition structure, batch was removed by centring: within each batch, every gene was mean-centred across the samples of that batch, leaving the gene-wise scale untouched (scaling was deliberately not applied, since with only nine samples per batch a per-batch variance estimate is unreliable and rescaling would distort the relative amplitude of gene responses). This is equivalent to removing an additive, gene-specific batch offset. PCA and the loading analysis were then repeated on the batch-centred matrix.

#### VI. Differential expression analysis

Differential expression analysis was performed with PyDESeq2 (v0.5.1), a Python re-implementation of the DESeq2 method, on the raw count matrix. The basal-medium samples (N2B27) were excluded from model fitting for the treatment contrasts, and a single model was fitted to the remaining conditions with the design ∼ Condition, treating condition as a categorical factor with N2B27 as the reference level. Size factors were estimated by the median-of-ratios method, gene-wise dispersions were estimated and shrunk towards a fitted mean–dispersion trend by empirical-Bayes shrinkage, and dispersion outliers were refitted after Cook’s-distance-based detection of count outliers (‘refit_cooks=True’). Significance was assessed by Wald tests on the log2 fold-change coefficients, and p-values were adjusted for multiple testing across genes by the Benjamini–Hochberg procedure; adjusted p-values below 0.05 were considered significant.

Seventeen pairwise contrasts were extracted from the fitted model, grouped into three families:

1. **Vehicle controls versus basal medium** — BSA vs N2B27 and DMSO vs N2B27, to quantify the transcriptional effect of the vehicles themselves.
2. **Dose–response within each arm** — Chi0.5, Chi1 and Chi3 versus DMSO; W50, W100 and W200 versus BSA, each dose compared against its own matched vehicle.
3. **Cross-arm comparisons** — each WNT dose (W50, W100, W200) against each CHIR dose (Chi0.5, Chi1, Chi3), nine contrasts in total, to test whether ligand and small-molecule pathway activation produce equivalent transcriptional states.

Full result tables (base mean, log2 fold change, standard error, Wald statistic, raw and adjusted p-value), sorted by adjusted p-value, were exported per contrast, together with a version restricted to the curated marker-gene panel.

GO enrichment analysis (Ashburner et al., 2000; The Gene Ontology Consortium et al., 2023; Thomas et al., 2022), examining terminologies involved in biological processes, was performed on the list of differentially expressed genes which were significantly altered by the change in Chiron or Wnt3a concentrations.

#### VII. Marker-gene expression heatmaps

Expression of a curated panel of developmental markers was visualised as heatmaps. Genes were min–max scaled across the displayed samples so that each gene spans the full colour range, making relative patterns across conditions comparable irrespective of absolute expression level. The three batch replicates of each condition are averaged.

#### VIII. Sensitivity analysis

Because the PCA indicated that batch 65 contributed substantially to the batch structure, the entire differential-expression pipeline (Sections 1.6–1.7) and the averaged marker heatmap (Section 1.8) were repeated after excluding all nine batch-65 samples, i.e. on the 18 samples of batches 56 and 59 with n = 2 replicates per condition. These results are reported separately and are used to confirm that the conclusions are not driven by a single experimental batch.

#### IX. Software

All analyses, except the GO enrichment analysis, were performed in Python 3.10.17. Data handling used pandas 2.2.3 and NumPy 2.2.5; PCA, feature-scaling and spline fitting used scikit-learn 1.6.1 and SciPy 1.15.2; differential expression used PyDESeq2 0.5.1 on AnnData 0.11.4; Figures 2B, D, E, and F were produced with matplotlib 3.10.1, seaborn 0.13.2, matplotlib-venn 1.1.2 and adjustText 1.3.0; tables were written with openpyxl 3.1.5. The complete, version-pinned software environment is provided as a conda specification ([environment.yml](environment.yml)) to allow exact reproduction.

### Hybridization Chain Reaction (HCR)

For sample fixation, gastruloids were washed 3X with PBS and fixed in 4% paraformaldehyde (PFA; Electron Microscopy Sciences, 15710) at 4°C overnight. The following day, samples were washed 3X with PBST (PBS without Ca^2+^/Mg^2+^ containing 0.1% Tween 20), dehydrated with a graded methanol series (25%, 50%, 75%, and 100%), and then stored at -20°C overnight.

Samples were rehydrated by sequential immersion in decreasing concentrations of methanol (75%, 50%, 25%, and 0% of methanol in PBST) and then pre-hybridized at 37°C for 30 minutes in probe hybridization buffer. After 30 minutes, the pre-hybridization buffer was replaced with the probe mix solution, which consisted of probe hybridization buffer containing 1 to 20 pmol of probes of the genes of interest. All probes used in this study were purchased from Molecular Instruments, Inc. Samples were incubated at 37°C overnight.

After the overnight incubation, samples were washed 4X 15 minutes with pre-warmed probe wash buffer at 37°C. Subsequently, samples were washed 3X 5 minutes with 5X SSCT (5X SSC containing 0.1% Tween 20) at room temperature. Samples were then pre-amplified for 30 minutes in amplification buffer at room temperature, and subsequently incubated with the hairpin solution overnight at room temperature in the dark. The hairpin solution was prepared with amplification buffer and contained 6 pmol of each hairpins, which were prepared according to the manufacturer’s protocol.

The following day, excess hairpin solution was removed by washing the samples six times (4 x 5 min, 2 x 30 min) with 5X SSCT at room temperature. Samples were then washed with PBST at room temperature for 5 minutes and then stained with 4’,6-Diamidino-2-Phenylindole, Dihydrochloride (DAPI, ThermoFisher, D1306) in PBST overnight at 4°C in the dark.

After the overnight incubation, excess DAPI was removed by washing the samples with PBST 2X 5 minutes at room temperature. Gastruloids were mounted on 26 x 76 mm microscopy slides (Deltalab, D100004) in RapiClear1.47 mounting media (Sunjin Lab, #RC147001). To prevent deformation of the gastruloids, spacers, which were created by folding the double-sided tape two to four times, were placed on the two ends of the slide. After placing the samples in the mounting media on the slides, 22 mm x 22 mm #1.5 coverslips (Epredia, BB02200220AC23MNZ0) were carefully placed on top of the spacers.

All images were taken with the Leica SP5 inverted confocal microscope, equipped with Leica HC PL APO 10x/0.40 CS or Leica HC PL APO 20x/0.70 CS microscope objectives at the Advanced Light Microscopy Unit of the Centre for Genomic Regulation (Barcelona, Spain). Confocal images of DAPI, Alexa Fluor 488, Alexa Fluor 546, and Alexa Fluor 647 were acquired with the 405, 458 Argon ion, 561, and 633 nm lasers. For each gastruloid, z-series optical sections were acquired using the LAS AF (Leica Microsystems) software. Z-series are displayed as maximum z-projections, unless stated otherwise. Brightness and contrast were adjusted using the ImageJ with FIJI image processing package (Schindelin et al., 2012) and Inkscape v1.4.3.

## Statistical analysis

All statistical analyses, excluding the bulk RNA-seq analysis, were performed using the GraphPad Prism version 10.2.0 (392) for Windows/Mac, GraphPad Software, Boston, Massachusetts USA, www.graphpad.com. The following statistical analyses were performed in this study: one-way ANOVA followed by Tukey’s multiple comparisons test, two-way ANOVA followed by Tukey’s multiple comparisons test, and two-tailed Pearson correlation analysis.

## Acknowledgements

We would like to acknowledge Dr. Beatriz Pérez Gonález, Dr. Izaskun Mallona and Raquel Flores Peirats for the useful discussions on the RT-qPCR optimization and assistance with the Chainy program. We would like to thank Dr. Sara Bonavia for the valuable discussions on the Activin concentrations. We extend our gratitude to Dr. Ben Steventon, Dr. David Turner and Dr. Premalatha Shathasivam for their insightful comments. We would like to acknowledge the Centro Nacional de Análisis Genómico institute (CNAG, Barcelona, Spain) for the RNA sequencing, Advanced Light Microscopy Unit of the Centre for Genomic Regulation (Barcelona, Spain) for their assistance with the Leica SP5 inverted confocal microscope, and Genomics Core Facility at the UPF (Barcelona, Spain) for their assistance with the qPCR machines.

## Grants/Contribution numbers

This work was supported by the ERC Advanced Grant (MiniEmbryoBlueprint_834580) and the Maria de Maeztu Program for Units of Excellence in R&D (Grant # CEX2018-000792-M) to AMA.

## Author contributions

SP and AMA conceived the project, interpreted the data, and wrote the manuscript. SP performed the experiments. GTC performed bioinformatic analysis and wrote the Bulk RNA-seq bioinformatic analysis methods section. SP prepared the figures, except for the PCA plot and RNA-seq heatmaps, which were prepared by GTC. SP and AMA reviewed and edited the paper.

## Competing interests

AMA is an inventor in two patents on Human Polarised Three-dimensional Cellular Aggregates PCT/GB2019/052670 and Polarised Three-dimensional Cellular Aggregates PCT/GB2019/052668.

Note: The research presented in this paper formed part of Soyeon Park’s PhD thesis in the Department of Biomedicine at the University of Pompeu Fabra (2026).

---

**Figure S1.**
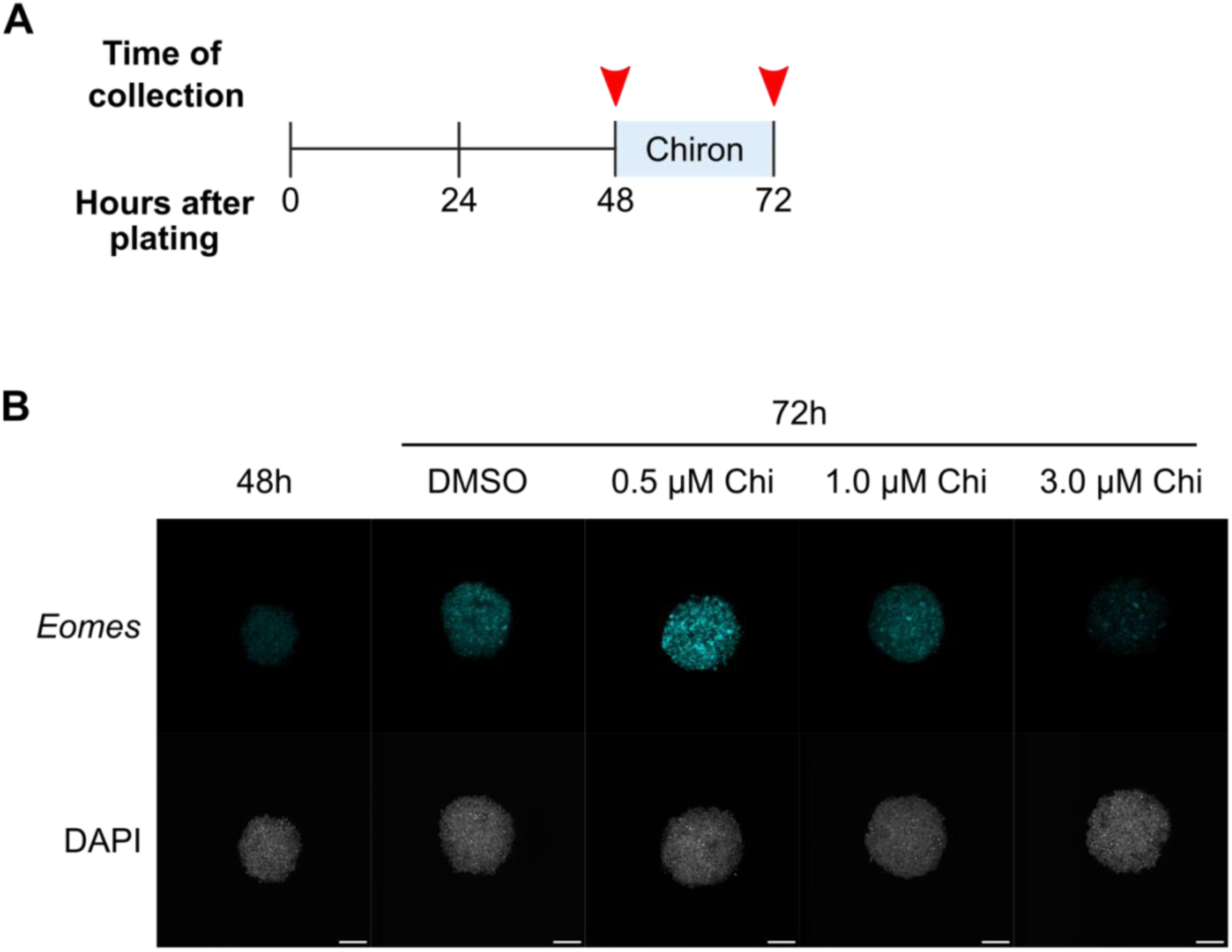
*Eomes* gene expression is suppressed in 72-hour gastruloids treated with 3.0 μM of Chiron. **(A)** Schematic diagram of the experimental timeline. Aggregates were treated with various doses of Chiron (0.5, 1.0, or 3.0 μM) or vehicle. Gastruloids were collected at 48 hpa (pre-treatment) and 72 hpa (24 hours post-treatment), as indicated by the red arrowheads. **(B)** HCR staining of *Eomes* mRNA (cyan) expression (n=1). DAPI was used to visualize chromatin (grey). Images are maximum intensity projections of confocal microscopy images of a representative gastruloid at 48 and 72 hpa. Scale bars = 100 μm.

**Table S1.**
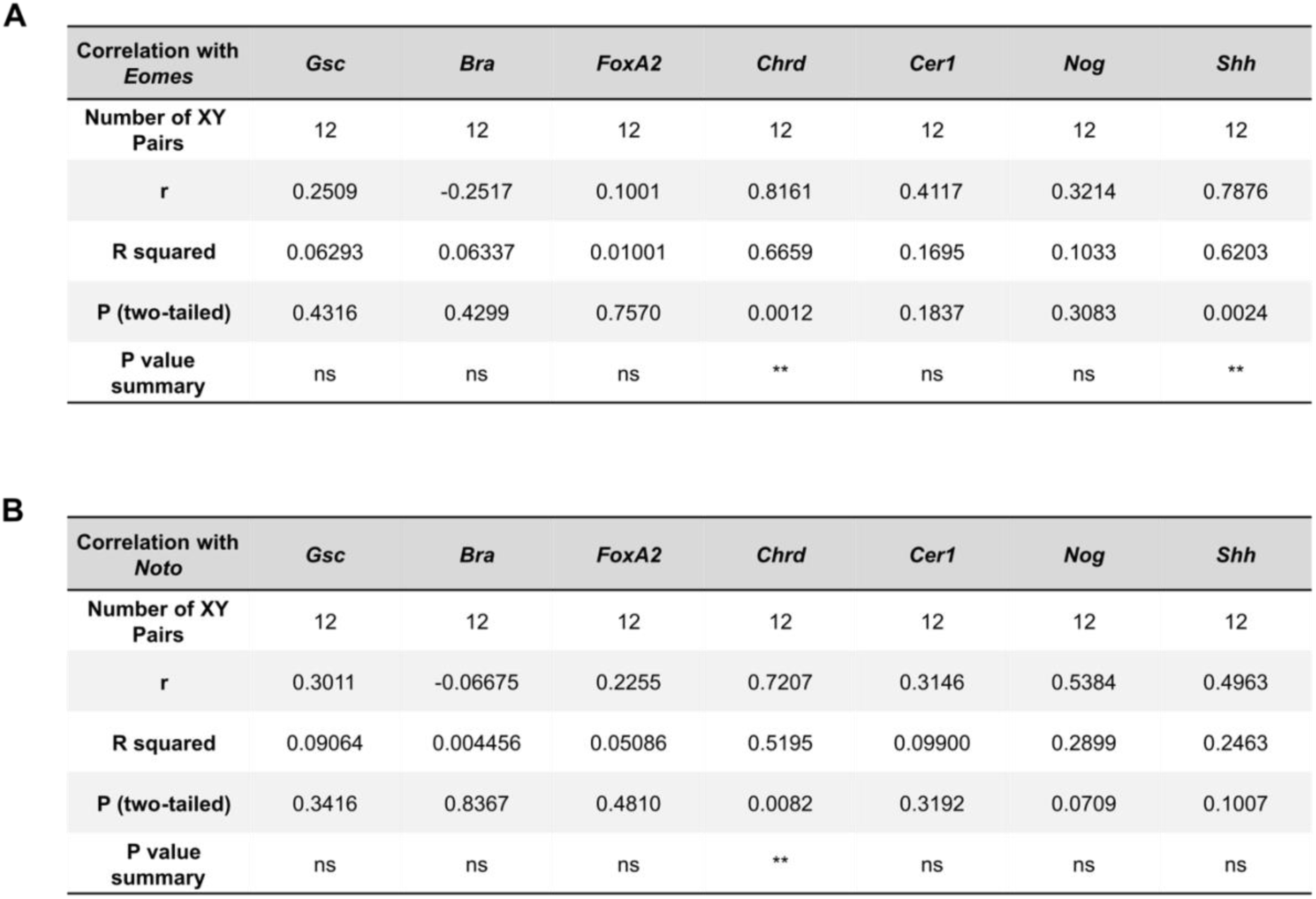
Pearson correlation analyses examining the relationship between peak expression of (A) *Eomes* or (B) *Noto* and anterior primitive streak- and notochord-related genes. Peak expression values of each gene were obtained from the Chiron concentration time course experiments, described in Fig.5, to perform two-tailed Pearson correlation analyses. * = p < 0.05, ** = p < 0.01, ns = not significant

| **A** |  |  |  |  |  |  |  |
| **Correlation with *Eomes*** | ***Gsc*** | ***Bra*** | ***FoxA2*** | ***Chrd*** | ***Cer1*** | ***Nog*** | ***Shh*** |
|---|---|---|---|---|---|---|---|
| **Number of XY Pairs** | 12 | 12 | 12 | 12 | 12 | 12 | 12 |
| **r** | 0.2509 | -0.2517 | 0.1001 | 0.8161 | 0.4117 | 0.3214 | 0.7876 |
| **R squared** | 0.06293 | 0.06337 | 0.01001 | 0.6659 | 0.1695 | 0.1033 | 0.6203 |
| **P (two-tailed)** | 0.4316 | 0.4299 | 0.7570 | 0.0012 | 0.1837 | 0.3083 | 0.0024 |
| **P value summary** | ns | ns | ns | ** | ns | ns | ** |
| **B** |  |  |  |  |  |  |  |
| **Correlation with *Noto*** | ***Gsc*** | ***Bra*** | ***FoxA2*** | ***Chrd*** | ***Cer1*** | ***Nog*** | ***Shh*** |
| **Number of XY Pairs** | 12 | 12 | 12 | 12 | 12 | 12 | 12 |
| **r** | 0.3011 | -0.06675 | 0.2255 | 0.7207 | 0.3146 | 0.5384 | 0.4963 |
| **R squared** | 0.09064 | 0.004456 | 0.05086 | 0.5195 | 0.09900 | 0.2899 | 0.2463 |
| **P (two-tailed)** | 0.3416 | 0.8367 | 0.4810 | 0.0082 | 0.3192 | 0.0709 | 0.1007 |
| **P value summary** | ns | ns | ns | ** | ns | ns | ns |

